# Orchestration of Fusarium boothii large flexivirus 1 and its defective RNA in the disruption of cellular membrane homeostasis and growth defects in *Fusarium boothii*

**DOI:** 10.64898/2026.12.03.770995

**Authors:** Vanshika Abbhi, Yurisa Sato, Maurizio Camagna, Kazuma Uesaka, Takamasa Suzuki, Adane Abraham, Haruhisa Suga, Nobuhiro Suzuki, Sotaro Chiba

**Affiliations:** Graduate School of Bioagricultural Sciences, Nagoya University, Furo-cho, Chikusa-ku, Nagoya 464-8601 Japan: (V.A.); (Y.S.); (M.C.); (K.U.); (S.C); College of Bioscience and Biotechnology, Chubu University, Kasugai, Japan: (T.S.); Department of Biological Sciences and Biotechnology, School of Life Sciences, Botswana International University of Science and Technology, Private Bag 16, Palapye, Botswana: (A.A.); Institute for Glyco-core Research, Gifu University, 1-1 Yanagido, Gifu 501-1193, Japan: (H.S.); Institute of Plant Science and Resources, Okayama University, Kurashiki 710-0046, Japan: (N.S.)

**Keywords:** *Fusarium boothii*, Fusarium boothii large flexivirus 1, defective RNA, sub-viral RNAs, mycovirus, hypovirulence, biocontrol

## Abstract

Defective RNAs (D-RNAs) are subviral elements generated from RNA viruses, often through internal deletions. Previously, we identified a 2,408 nt D-RNA derived from Fusarium boothii large flexivirus 1 (FbLFV1; 12,579 nt) in a naturally infected *Fusarium boothii* strain Ep-BL13. The D-RNA-containing isolate exhibited severely restricted vegetative growth, abnormal conidial development, and reduced virulence on wheat spikelets compared with isolates lacking D-RNA. The hypovirulence was specifically attributed to the D-RNA and its coding ORF (D-ORF) protein, rather than to FbLFV1 alone, distinguishing it from most reported hypovirulences and D-RNAs. In this study, the mechanism underlying fungal growth defects mediated by FbLFV1 and its D-RNA was elucidated. Transcriptomic analysis revealed extensive alterations in membrane-associated processes, including lipid metabolism, vesicle-mediated transport, and transporter expression. Moreover, reduced membrane-associated sterol was observed, and this was supported by ergosterol quantification and RT-qPCR analysis of sterol biosynthesis genes under specific culture conditions. These findings suggest that impaired membrane homeostasis contributes to the growth-restriction phenotype associated with FbLFV1 and its D-RNA. Furthermore, the D-RNA-containing isolate exhibited distinct responses to environmental stresses and nutrient availability, with partial growth improvement under osmotic stress and minimal-medium conditions compared with nutrient-rich medium. These observations suggest that the infection-associated physiological alterations are strongly influenced by environmental conditions. Collectively, our findings provide insights into the relationship between virus-derived D-RNAs, fungal membrane homeostasis, and growth defects, highlighting their potential relevance to the development of mycovirus-based biological control strategies.

**Highlights:**

- A RNA (D-RNA) of a tymo-like virus is linked to impaired spore formation and hyphal growth.
- RNA-seq reveals altered expression of genes associated with membrane processes and transporters by FbLFV1 and its D-RNA.
- Ergosterol biosynthesis gene expression and membrane sterol levels are significantly reduced by the D-RNA.
- Stress conditions partially alleviate growth restriction in the infected isolate.

## 1. Introduction

Mycoviruses are viruses that infect fungi and have attracted considerable attention because of their potential to alter fungal physiology and pathogenicity. The first evidence of a mycovirus infection was reported through the detection of virus-like particles in the degenerating fruiting bodies of the cultivated mushroom *Agaricus bisporus* (Hollings, 1962). A major advancement in mycovirus research was the discovery of hypovirulence-associated viral infections in *Cryphonectria parasitica*, the causal agent of chestnut blight (Anagnostakis, 1987). Hypovirulence, characterized by reduced fungal pathogenicity, was found to be transmissible through hyphal anastomosis between vegetatively compatible strains and associated with the presence of double-stranded RNA (dsRNA) elements (Anagnostakis, 1982). These were subsequently identified as Cryphonectria parasitica hypovirus 1 (CHV1), which became a well-established model for mycovirus-mediated hypovirulence and biological control of fungal diseases (Chen et al., 1994; Nuss, 1992).

Since then, advances in high-throughput sequencing have uncovered an ever-expanding diversity of mycoviruses, many of which are RNA viruses, but this may be biased by screening methods applied, and strains attenuating host fungal pathogenicity have been discovered in a tiny fraction of these discovered mycoviruses. According to the International Committee on Taxonomy of Viruses (ICTV), most known mycoviruses possess dsRNA or positive-sense single-stranded RNA [(+)ssRNA] genomes, with fewer viruses classified under negative-sense (-)ssRNA and ssDNA groups; to date, double-stranded DNA (dsDNA) mycoviruses have rarely been identified (Hough et al., 2023; Sato et al., 2023b, 2023a; Walker et al., 2020; Myers et al., 2026).

The genomic complexity of RNA mycoviruses is further increased by the generation of subviral RNA elements, including defective RNAs (D-RNAs) and satellite RNAs (satRNAs). D-RNAs are internally deleted derivatives of parental viral genomes that lack essential coding regions required for autonomous replication. Nevertheless, they retain conserved cis-acting elements necessary for recognition by the viral replication machinery and therefore replicate only in the presence of their cognate helper virus (Budzyńska et al., 2022; Simon et al., 2004). In most cases, D-RNAs alone are non-infectious and asymptomatic (Ye et al., 2025). Additionally, RNA viruses can generate multiple species of D-RNAs *de novo*, as observed in *C. parasitica* strain EP713, which were historically designated based on size as L- (CHV1 genome replicative form), M-, and S- (D-RNA replicative form) dsRNAs (Shapira et al., 1991a, 1991b). Moreover, D-RNAs that interfere with their parent virus accumulation and replication are given a separate designation—Defective-Interfering RNAs (DI-RNAs) (Pathak and Nagy, 2009). In contrast, satRNAs are subviral elements that lack sequence similarity to the parent virus but often possess protein-coding capacity. However, they depend on the parent virus for replication, similar to D-RNAs. It remains unclear how satRNAs associate with parent viruses (Deng and Boland, 2004; Hassan et al., 2024; Urayama et al., 2014).

In our previous study (Mizutani et al., 2018), we reported three strains of *Fusarium boothii*—Ep-BL13, Ep-BL14, and Ep-N28—from wheat spikelets exhibiting symptoms of Fusarium head blight (FHB) in Ethiopia. All three strains were found to be infected with a common (+)ssRNA virus, Fusarium boothii mitovirus 1 (FbMV1; ∼3 kbp). Notably, the Ep-BL13 strain harbored two additional (+)ssRNA elements: Fusarium boothii large flexivirus 1 (FbLFV1; 12,579 nt) with a single large open reading frame (ORF) coding capacity, and a naturally occurring defective RNA (D-RNA; 2,408 nt). Genomic analysis revealed that the D-RNA was generated by an internal deletion of a large portion (1,066 to 11,235 nt) of the FbLFV1 genome, with the remaining upstream and downstream sequences similar to FbLFV1. The deletion was in-frame; thus, the D-RNA retains the coding capacity of the N- and C-terminal parts of the original protein. In addition, a single nucleotide deletion at −5 nt from the stop codon resulted in a frame shift, altering the position of the termination codon relative to the FbLFV1 ORF and resulting in an extra 36 amino acids (aa). The D-RNA retained an ORF encoding a truncated, non-functional RNA-dependent RNA polymerase (RdRp) motif, along with the PHA03247 domain, whose function is yet unknown (Mizutani et al., 2018). Importantly, the D-RNA-encoded protein was responsible for conferring hypovirulence to the host *F. boothii* in the presence of the parental virus FbLFV1 (Sato et al., 2026). However, the molecular mechanisms underlying this D-RNA-mediated hypovirulence remained unclear, and this raises the question of whether hypovirulence by this D-RNA and other mycoviruses is similarly induced.

In the present study, we demonstrate that the presence of the D-RNA associated with FbLFV1 is linked to growth defects of the fungal host Ep-BL13, accompanied by altered plasma membrane integrity and extensive transcriptional reprogramming of cellular processes involved in membrane homeostasis.

## 2. Material and methods

### 2.1. Fungal Strains, Culture Conditions, and Stress Tolerance Assays

The hypovirulent *F. boothii* strain Ep-BL13, infected with FbMV1, FbLFV1, and its D-RNA, was used and maintained as previously described (Mizutani et al., 2018). *F. graminearum* sensu stricto (s.str.) isolate 0407011 was used as a reference strain, since no virus-free isogenic strain of *F. boothii* Ep-BL13 was available. Partially virus-cured derivatives were generated by single spore isolation (SSI) (Sato et al., 2026). Characteristics of these biological materials are summarized in Table 1. These were maintained on potato dextrose agar (PDA; Nissui Pharmaceutical, Tokyo, Japan) or on those overlaid with cellophane at 25°C for 7 days.

**Table 1.**
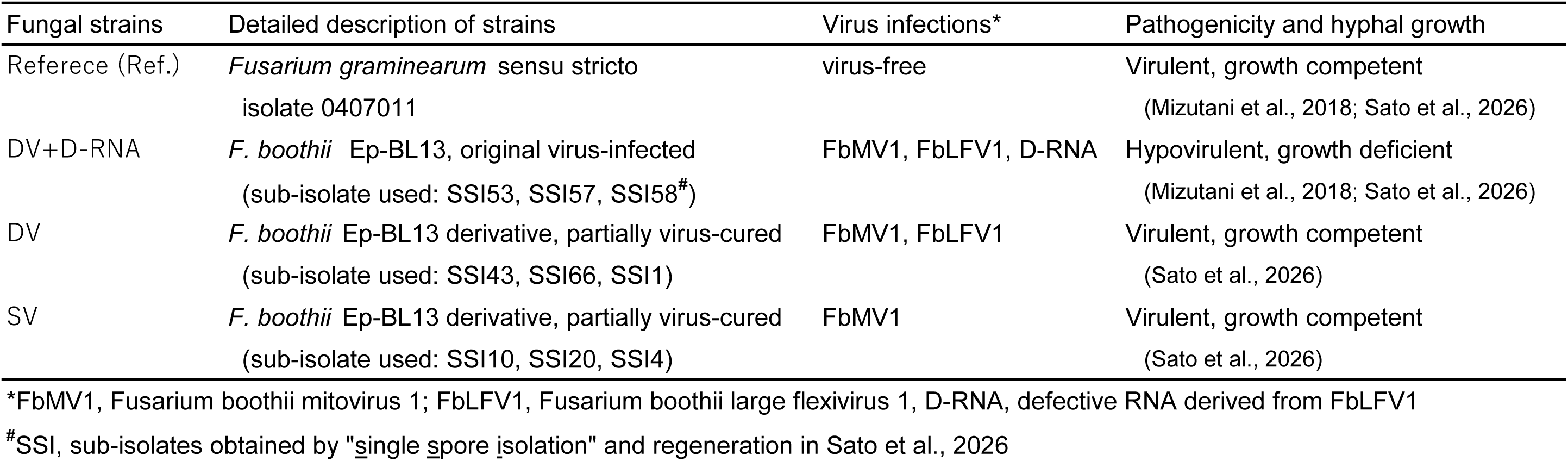
List of fungal and viral materials used in this study.

| Fungal strains | Detailed description of strains | Virus infections* | Pathogenicity and hyphal growth |
|---|---|---|---|
| Referece (Ref.) | *Fusarium graminearum* sensu stricto<br>isolate 0407011 | virus-free | Virulent, growth competent<br>(Mizutani et al., 2018; Sato et al., 2026) |
| DV+D-RNA | *F. boothii* Ep-BL13, original virus-infected<br>(sub-isolate used: SSI53, SSI57, SSI58<sup>#</sup>) | FbMV1, FbLFV1, D-RNA | Hypovirulent, growth deficient<br>(Mizutani et al., 2018; Sato et al., 2026) |
| DV | *F. boothii* Ep-BL13 derivative, partially virus-cured<br>(sub-isolate used: SSI43, SSI66, SSI1) | FbMV1, FbLFV1 | Virulent, growth competent<br>(Sato et al., 2026) |
| SV | *F. boothii* Ep-BL13 derivative, partially virus-cured<br>(sub-isolate used: SSI10, SSI20, SSI4) | FbMV1 | Virulent, growth competent<br>(Sato et al., 2026) |

\*FbMV1, Fusarium boothii mitovirus 1; FbLFV1, Fusarium boothii large flexivirus 1, D-RNA, defective RNA derived from FbLFV1
<sup>#</sup>SSI, sub-isolates obtained by "single spore isolation" and regeneration in Sato et al., 2026

To compare fungal biomass production, D-RNA-possessing and D-RNA-free *F. boothii* isolates, together with *F. graminearum* s.str. strain, were cultured in potato dextrose broth (PDB) as shown in Figure S1A. After 7 days of incubation at 25°C with shaking (140 rpm), mycelia were harvested using Miracloth (Millipore, USA), excess medium was removed by blotting on sterile filter paper, and the fresh mycelial weight was recorded.

For stress tolerance assays, 5-mm mycelial plugs excised from the actively growing colony margin were inoculated onto PDA supplemented with either 0.05% (w/v) sodium dodecyl sulfate (SDS), 1% (w/v) Congo red, 1 M NaCl, or 2.5 M sorbitol. Essential oil (EO) sensitivity was evaluated using cinnamon bark (*Cinnamomum zeylanicum*), palmarosa (*Cymbopogon martini*), and oregano (*Origanum vulgare*) oils. Essential oils (EOs) were prepared as 100,000 ppm stock solutions in absolute ethanol and incorporated into PDA (Gwiazdowska et al., 2022; Perczak et al., 2020, 2019).

To assess the function of D-RNA with chemical fungicides, four commercial fungicides representing different Fungicide Resistance Action Committee (FRAC) modes of action were incorporated into PDA at final concentrations of 200 or 400 ppm. All the plates were incubated at 25 °C for 5-7 days, after which the colony diameters were measured and expressed relative to *F. graminearum* s.str. All experiments were performed with three independent biological replicates, each consisting of three technical replicates.

### 2.2. Conidiation and Conidial Germination Assays

Mung bean medium was prepared by boiling 10 g of mung beans in 500 mL of distilled water for 1 h, then filtering through Miracloth and sterilizing at 121°C for 15 min. Mycelial plugs (5 mm diameter) from 7-day-old PDA cultures were inoculated into sterile mung bean medium and incubated at 25 °C with shaking at 140 rpm in the dark for 7–10 days until conidiophore and conidial formation were observed.

Conidia were collected by filtration through a 70-µm cell strainer (Falcon) and quantified using a hemocytometer. For germination assays, 100 µL of conidial suspension (1 × 10⁸ conidia mL⁻¹) was inoculated into 50 mL of sterile PDB and incubated at 25°C with shaking (140 rpm). Germination was assessed after 9 h and 24 h by microscopic observation.

### 2.3. Total RNA extraction, RT-PCR, and quantitative RT-PCR (qRT-PCR)

Total RNA was extracted from fungal mycelia as previously described (Sato et al., 2026), and genomic DNA was removed using RNase-free RQ1 DNase I (Promega, Madison, WI, USA). For virus detection, cDNA was synthesized using ReverTra Ace-α (TOYOBO) according to the manufacturer’s protocol, followed by multiplex RT-PCR with virus-specific primers and GoTaq® Green Master Mix (Promega) (Sato et al., 2026). For quantitative gene expression analysis, total RNA was isolated using the Rneasy Plus Universal Mini Kit (Qiagen) in combination with QIAzol Lysis Reagent. First-strand cDNA synthesis was performed using the ReverTra Ace qPCR RT Master Mix with gDNA Remover (TOYOBO). RT-qPCR was carried out using the THUNDERBIRD SYBR qPCR Mix (TOYOBO) to evaluate the expression of ergosterol biosynthesis genes with elongation factor 1-alpha (ef1α, FGSG_08811) as the internal control. Relative expression levels were calculated using the 2^ΔΔCT method. All reactions were performed in triplicate using three independent biological replicates. Primers used in this study are summarized in Supplementary Table S1.

### 2.4. RNA-seq and data analysis

*F. boothii* isolates mentioned in Table 1 were cultured in PDB for 5 days in the dark at room temperature. Total RNA was extracted using the Rneasy® Plant Mini Kit (Qiagen). Polyadenylated mRNA was purified from total RNA using the PolyATtract® mRNA Isolation System (Promega) according to the manufacturer’s instructions. First- and second-strand cDNA synthesis was performed using the NEBNext First and Second Strand Synthesis Enzyme Mixes (New England Biolabs), followed by library preparation and sequencing on the Illumina HiSeq platform to generate 100-bp single-end reads. The raw sequencing data have been deposited in the NCBI Sequence Read Archive (SRA) under Bioproject accession number PRJNA1483803.

RNA-seq data were analyzed using the HISAT2-pipeline v1.0.8 (Camagna, 2022), incorporating HISAT2 v2.2.1 for read alignment, StringTie v2.2.1 for transcript assembly, and DESeq2 v1.42.1 for differential expression analysis. Genes with an adjusted P-value (padj) < 0.05 and an absolute log₂ fold change (|log₂FC|) ≥ 1 were considered differentially expressed genes (DEGs).

To evaluate the transcriptional responses associated with FbLFV1 and its D-RNA, three pairwise comparisons were performed among isolates categorized in respective groups: [SV vs DV], [SV vs DV+D-RNA], and [DV vs DV+D-RNA] (Table 1). For each comparison, gene expression in the second group was analyzed relative to that of the first group. Consequently, positive log₂ fold-change values indicate genes upregulated in the second group, whereas negative values indicate downregulated genes. DEGs identified from each comparison were subsequently used for comparative analyses, including Venn diagram construction, Gene Ontology (GO) enrichment analysis, and downstream functional annotation. GO enrichment analysis was performed using ShinyGO (Ge et al., 2020), and figures were generated using SRPLOT (Tang et al., 2023).

### 2.5. Hyphal Staining and Microscopy

Conidiophores and conidia were prepared in the mung bean medium as mentioned above. Their morphology was observed under bright-field illumination using an Olympus BX51 microscope. Multiple pictures were taken at 7 days post-inoculation (dpi). Similarly, conidial germination was observed at 9 h and 24 h post-inoculation in PDB.

To examine hyphal membrane organization and cell wall morphology, freshly germinated hyphae were stained with the fluorescent sterol-binding antibiotic filipin III (Sigma; derived from Streptomyces filipinensis) and Calcofluor white (CFW; Sigma-Aldrich), respectively. For filipin staining, hyphae were incubated with 100 µL of staining solution at a final concentration of 1 µg/mL for 20 min at room temperature in the dark, followed by two washes with phosphate-buffered saline (PBS) to remove residual dye. For CFW staining, hyphae were treated with CFW according to the manufacturer’s instructions to visualize the hyphal cell wall and septa. Fluorescence was observed using the same microscope with a DAPI filter, with uniform excitation and filter conditions across specimens. Fluorescence was quantified using Fiji/ImageJ software (Schindelin et al., 2012). Regions of interest corresponding to the stained hyphal regions were selected, and the mean fluorescence intensity was measured.

### 2.6. Determination of essential oil compositions by GC-MS

The chemical composition of each essential oil (EO) was analyzed using gas chromatography-mass spectrometry (GC-MS) on an Agilent 7890A GC system (Agilent Technologies, USA) equipped with a DuraBond Ultra Inert column (30 m length × 0.25 mm internal diameter × 0.25 μm film thickness). The oven temperature was initially held at 30 °C for 10 min, then ramped to 280 °C at 10 °C/min, and finally to 300 °C at 40 °C/min. A 1 μL aliquot of each EO, diluted in ethyl acetate, was injected in splitless mode. Compound identification was performed by comparing the mass spectra with entries in the NIST Mass Spectrometry Library (NIST08.L).

## 3. Results

### 3.1 Defective RNA (D-RNA) is responsible for reducing the pathogenicity of *F. boothii*

To determine which viral element (FbMV1, FbLFV1, and D-RNA) was responsible for hypovirulence in the strain Ep-BL13, partially virus-cured *F. boothii* isogenic isolates were obtained previously by SSI and confirmed by multiplex RT-PCR (Sato et al., 2026). Here, three kinds of isolates were established (Table 1): 1) only the FbMV1-infected isolate (single virus; SV), 2) the FbLFV1 and FbMV1 co-infected isolate (double virus; DV), and 3) identical to Ep-BL13, infected with both viruses and D-RNA (double virus + D-RNA; DV+D-RNA). Figure 1A illustrates the virus combinations for clarification. Despite repeated attempts, no FbMV1-free isolate has been obtained, owing to the mitochondrial replication of FbMV1 and the inheritance of mitochondria during conidium formation.

**Fig. 1.**
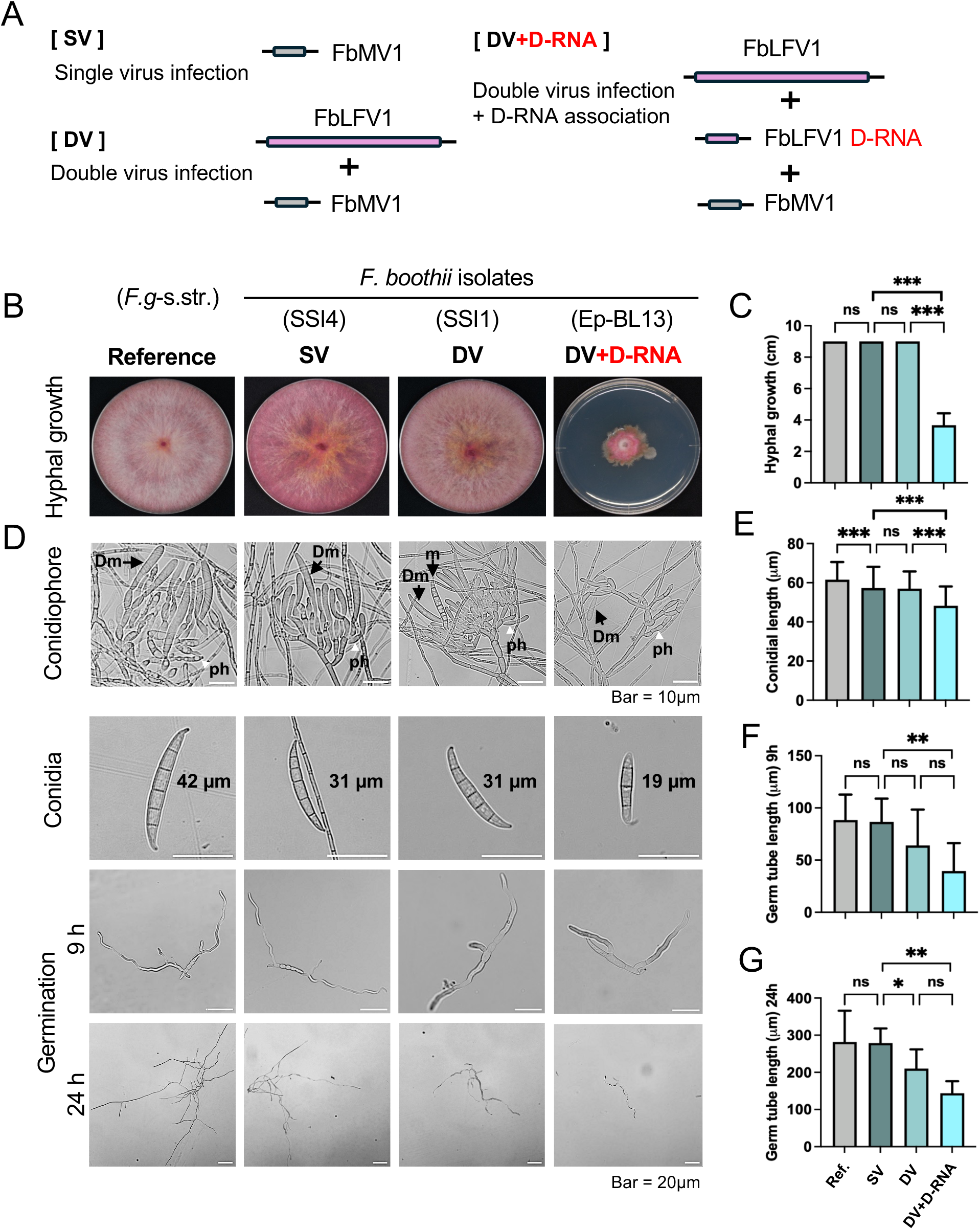
Biological characterization of *Fusarium boothii* Ep-BL13, its FbLFV1 and D-RNA-cured variants, and *Fusarium graminearum* sensu stricto (*F.g*-s.str.). **(A)** A schematic diagram illustrating the virus combinations. **(B)** Colony morphology of fungal strains grown on PDA for 7 days at 25 ℃. *F. boothii* SSI4 is an Ep-BL13 variant infected only with FbMV1 (single-virus, SV); SSI1 is a variant infected by FbMV1 and FbLFV1 (double-virus, DV); and Ep-BL13 is the original isolate infected with three ssRNA viral elements (FbMV1, FbLFV1, and D-RNA: DV+D-RNA). *F.g*-s.str. is used as a virus-free reference strain. **(C)** Quantitative measurement of radial colony growth (cm) after 7 days on PDA medium (mean ± SD, n = 5). **(D)** Microscopic observation of conidiophore structures and conidial germination. DV+D-RNA exhibited severely deformed conidiophores with abnormal phialides (ph; shown with white triangle) bearing deformed developing macroconidia (Dm; shown with black arrow), whereas SV, DV, and reference strains formed larger and structurally normal conidiophores with properly developed macroconidia (m). DV+D-RNA also produced smaller conidia with reduced germ tube elongation at both 9 h and 24 h post-inoculation. **(E)** Quantitative analysis of conidial size (µm) among fungal strains (mean ± SD, n = 180). **(F and G)** Quantitative analysis of germ tube length at 9 h (F) and 24 h (G) post-inoculation (mean ± SD, n = 10). Statistical analyses were performed using One-way ANOVA followed by Tukey’s HSD post-hoc test. ns, non-significant; \**p* < 0.05; \*\**p* < 0.01; \*\*\**p* < 0.001.

Colony morphology and mycelial growth of the original strain Ep-BL13 (DV+D-RNA) were compared with SV, DV, and reference *F. graminearum* in both PDA solid media and PDB liquid media. Only the D-RNA-possessing strain Ep-BL13 (DV+D-RNA) exhibited slowed and abnormal mycelial growth on PDA, characterized by reduced aerial hyphae, consistent with previous observations (Sato et al., 2026), while DV and SV exhibited similar hyphal growth and dense aerial hyphae as the reference *F.graminearum* (Figure 1B, C). Similarly, when cultured in PDB, the hyphal mass of Ep-BL13 (DV+D-RNA) appeared visibly reduced compared with the D-RNA-free isolates and the reference strain. Although measurement of fresh mycelial weight revealed no statistically significant differences among the strains, a trend toward reduced biomass was observed (Ref.≒SV>DV>DV+D-RNA; Supplementary Figure S1). These observations indicated that the clear differences between Ep-BL13 and others could be highlighted in PDA, while subtle differences among the three viral entities might be captured in PDB culture.

### 3.2. D-RNA impairs asexual sporulation and germ tube elongation (number of septa mentioned)

At a microscopic level, the presence of D-RNA was found to negatively impact asexual reproduction by altering both conidiogenesis and conidial germination. The Ep-BL13, a DV+D-RNA original strain, produced deformed conidiophores with irregularly shaped phialides (ph; shown by white triangle) bearing smaller-sized developing macroconidia (Dm; shown by black arrow) (Figure 1D). In contrast, D-RNA-free isolates formed large, well-structured conidiophores (Figure 1D) that supported mature macroconidium (m) development (Figure 1D, see the one in DV). Consistently, the malformed conidiophores of Ep-BL13 (DV+D-RNA) generated significantly smaller conidia, while those of D-RNA-free strains (SV, DV, and reference) produced larger conidia (Figures 1D and E). In addition to their reduced size, the macroconidia of Ep-BL13 exhibited fewer septa (three septa) than those of D-RNA-free strains (SV, DV, and reference), having five septa (Figure 1D). Germ-tube growth of D-RNA-harboring Ep-BL13 at both 9 h (Figures 1D and F) and 24 h (Figures 1 D and G) was similarly reduced compared with those of D-RNA-free isolates, suggesting an association of D-RNA with spore production and germination. DV showed slightly slower germ-tube growth than SV, although this was not statistically significant (Figures 1D, F, and G); thus, FbLFV1 might have a mild effect on growth. Importantly, infection by D-RNA-carrying FbLFV1did not reduce overall conidial production (DV+D-RNA), demonstrating that despite structural deformities, its conidiophores retain a comparable capacity for conidia formation to SV and DV (Supplementary Figure S2). None of the *F. boothii* strains here could produce conidia as long and as many as the reference *F. graminearum*, leaving a question about the effect of FbMV1 in *F. boothii* strains (Figure 1D and Supplementary Figure S2).

### 3.3. Genome-wide analysis of host gene expression using RNA-seq

To investigate the molecular basis of FbLFV1 and D-RNA-associated fungal growth defects, total RNA was extracted from three independent isolates from each category— SV, DV, and DV+D-RNA (Table 1), grown in PDB and subjected to RNA sequencing. Reads were mapped to the F. graminearum PH-1 genome (NCBI RefSeq accession no. GCF_000240135.3), yielding high mapping efficiencies across all samples (Supplementary Table S2). Principal component analysis (PCA) and sample-to-sample correlation analysis demonstrated strong reproducibility among biological replicates in DV+D-RNA, while modest reproducibility in SV and DV, and clear separation of the three fungal groups, confirming the robustness of the RNA-seq dataset for downstream analysis (Supplementary Figure S3).

Differential expression analysis was performed using three pairwise comparisons: SV vs. DV, SV vs. DV+D-RNA, and DV vs. DV+D-RNA. DEGs, including gene IDs, log2-fold change, p-value, and gene annotation, are detailed in Supplementary Tables S3-S5. As only SV lacked FbLFV1, we compared the SV and DV+D-RNA lines to it using differential expression analysis to elucidate the transcriptional changes caused by FbLFV1 in combination with D-RNA. In addition, we compared DV with DV+D-RNA to gain insights into the transcriptional response to the presence of D-RNA. Comparative analysis revealed that FbLFV1 and D-RNA were the major drivers of host transcriptional reprogramming (Figure 2A). Venn diagram analysis identified 366, 791, and 432 DEGs unique to the [SV vs. DV], [SV vs. DV+D-RNA], and [DV vs. DV+D-RNA] comparisons, respectively. In addition, 1,289 DEGs were shared exclusively between the [SV vs. DV+D-RNA] and [DV vs. DV+D-RNA] comparisons, indicating a conserved transcriptional response associated with D-RNA across virus-infection backgrounds. A further 117 DEGs were common to all three comparisons, which may contain genes involved in a core host response to viral infection.

**Fig. 2.**
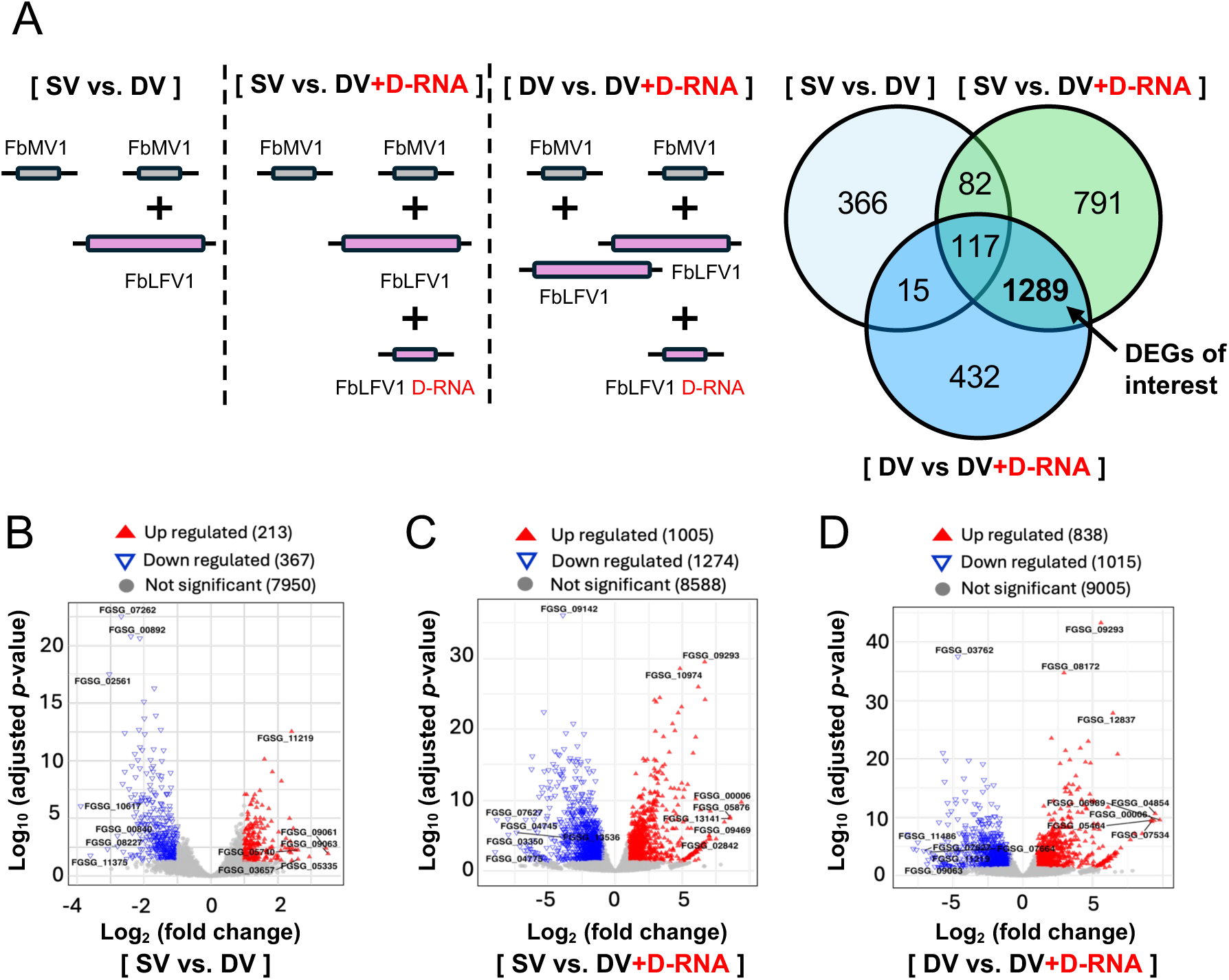
Transcriptomic alterations associated with FbLFV1 and D-RNA in *Fusarium boothii*. **(A)** Venn diagram summarizing the distribution of differentially expressed genes (DEGs) among the three comparison groups: [single-virus (SV) vs. double-virus (DV)], [SV vs. DV+D-RNA], and [DV vs. DV+D-RNA]. A schematic diagram illustrating the virus combinations is provided for clarity. The largest overlap (1289 genes) between [SV vs. DV+D-RNA] and [DV vs. DV+D-RNA] represents conserved transcriptional responses associated with D-RNA irrespective of the comparison background. **(B, C, and D)** Volcano plot displaying DEGs between SV vs. DV (B), SV vs. DV+D-RNA (C), and DV vs. DV+D-RNA strains (D). The x-axis represents log₂ fold change values, while the y-axis represents −log₁₀ adjusted *p*-values. Red and blue triangles indicate significantly upregulated and downregulated genes, respectively, and grey circles represent non-significantly regulated genes. Gene IDs of highly significant DEGs are indicated. Differential expression thresholds were set at log₂ fold change > 1 or < −1 with an adjusted *p*-value ≤ 0.05.

The corresponding volcano plots further illustrate the magnitude and direction of differential expression in each comparison (Figures 2B–D). The [SV vs. DV] comparison showed fewer differentially expressed genes than either D-RNA-containing comparison, whereas both D-RNA-containing comparisons displayed broader distributions of significantly up- and down-regulated genes. Together, the Venn diagram and volcano plots indicate that the presence of the D-RNA is associated with a broader and more conserved transcriptional reprogramming than FbLFV1 infection alone.

### 3.4. Gene Ontology enrichment analysis of D-RNA-associated DEGs

To characterize transcriptional changes associated with the D-RNA-containing infection state, Gene Ontology (GO) enrichment analysis was performed on 1,289 DEGs shared between the [SV vs. DV+D-RNA] and [DV vs. DV+D-RNA] comparisons (Figure 3). Enriched terms were examined across three GO categories: biological process (BP), cellular component (CC), and molecular process (MP).

**Fig. 3.**
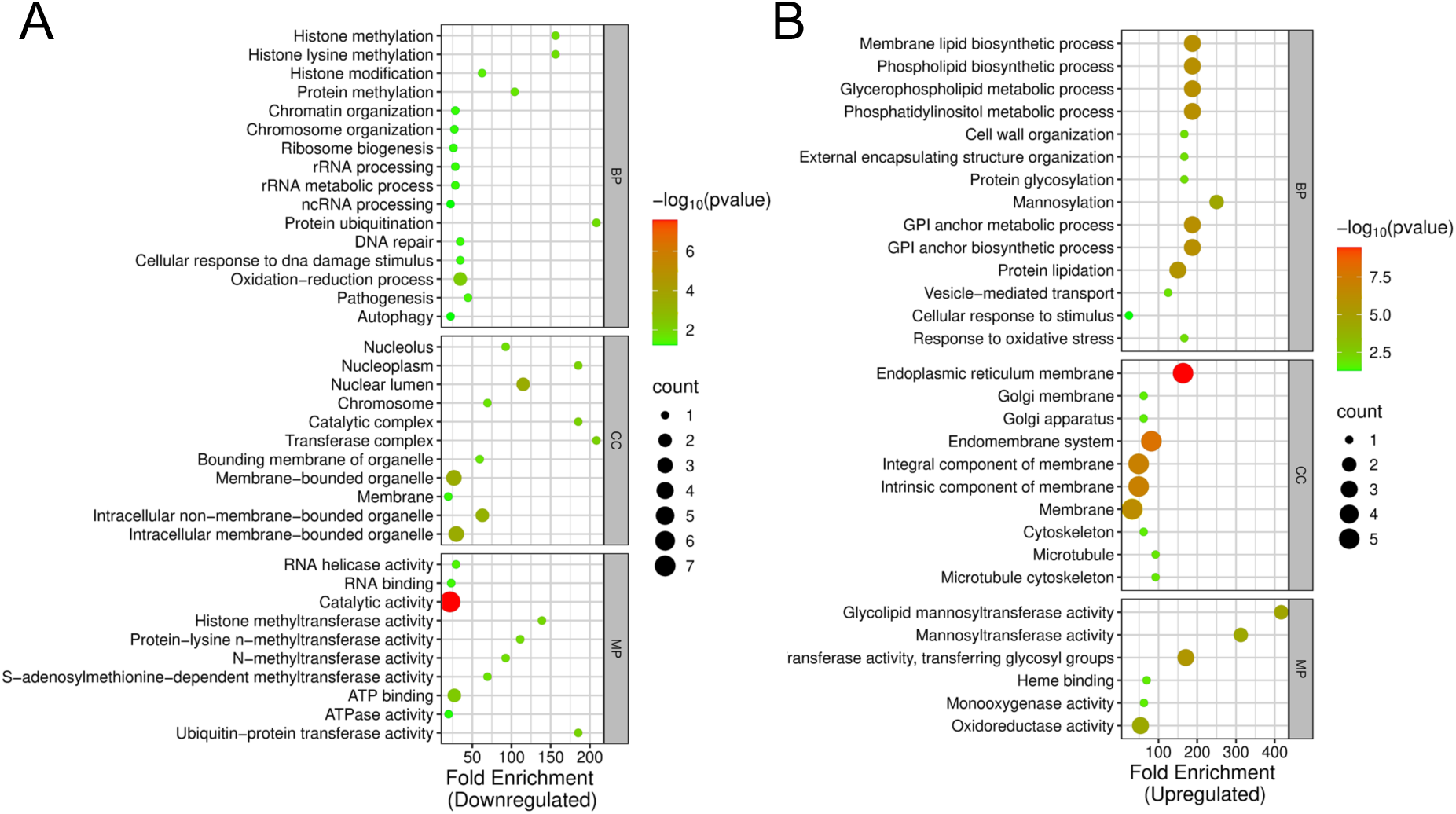
Gene Ontology (GO) enrichment analysis of down-regulated (A) and upregulated (B) genes among the 1289 common DEGs shared between [SV vs. DV+D-RNA] and [DV vs. DV+D-RNA] comparisons. Differential expression thresholds were set at log₂ fold change > 1 or < −1 with an adjusted *p*-value ≤ 0.05. BP: Biological process, CC: Cellular component, MP: Molecular process. The GO count is represented by the circle size, and statistical significance is indicated by *p*-values highlighted by color coding, as shown. The x-axis indicates fold enrichment of down- or upregulated genes.

In the BP category, downregulated DEGs were enriched in histone methylation-related processes, whereas upregulated DEGs showed prominent enrichment in membrane lipid biosynthesis, phospholipid and glycerophospholipid metabolism, and GPI-anchor biosynthesis (Figures 3A and B). In the CC category, downregulated DEGs were associated with nuclear and membrane compartments, while upregulated DEGs showed strong enrichment in the endoplasmic reticulum membrane, endomembrane system, and membrane-associated components. In the MP category, downregulated DEGs were enriched in catalytic activity, whereas upregulated DEGs were predominantly enriched in glycolipid mannosyltransferase activity and transferase activity involving glycosyl groups.

Overall, these enrichment patterns indicated that the D-RNA-harboring FbLFV1 infection state was associated with reduced expression of genes involved in nuclear regulatory functions and increased expression of genes associated with membrane lipid metabolism and glycosylation.

### 3.5. Differential expression of membrane transporter genes in D-RNA-harboring isolates

Given the enrichment of membrane-associated processes in the GO analysis, we further examined the expression profiles of membrane transporter-related genes in the [SV vs. DV+D-RNA] and [DV vs. DV+D-RNA] comparisons. Differentially expressed transporter genes were classified into major families, including ATP-binding cassette (ABC), major facilitator superfamily (MFS), sugar, amino acid, ion, and other transporters. The heatmap revealed that transporter-related genes, particularly those belonging to the ABC and MFS families, were predominantly downregulated in both comparisons (Figure 4A). Genes identified as differentially expressed in only one comparison were displayed without a log2 fold-change value in the other comparison.

**Fig. 4.**
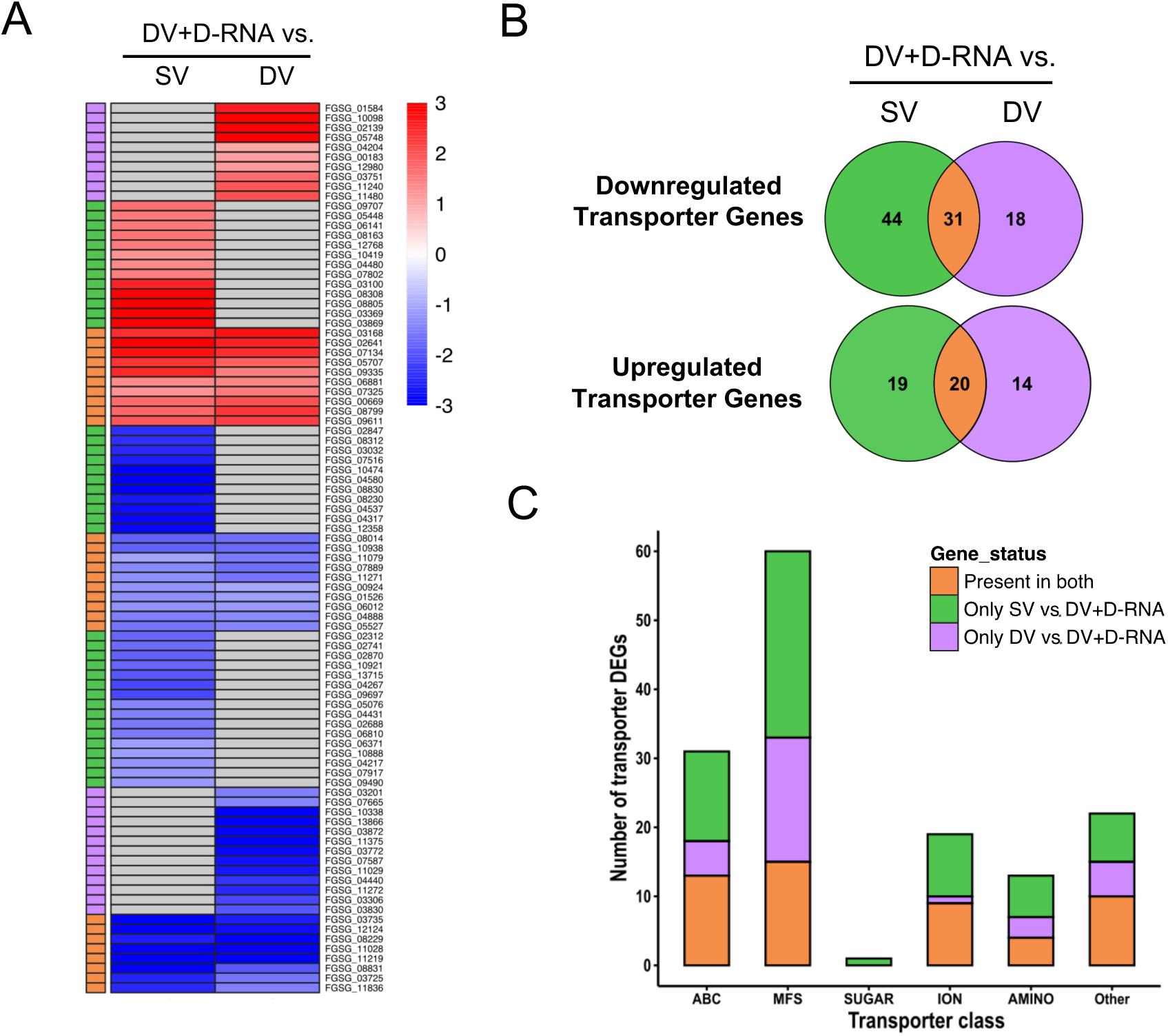
Differential expression of membrane transporter genes associated with the presence of D-RNA. **(A)** Heatmap showing log_2_ fold changes of ABC and MFS transporter-related genes identified as differentially expressed in either the [SV vs. DV+D-RNA] or [DV vs. DV+D-RNA] comparison. Red and blue color gradients indicate up- and down-regulated genes, respectively, while grey indicates those showing no significant differences in the corresponding comparison. **(B)** Venn diagram illustrating the number of up- and down-regulated transporter genes. **(C)** Number of transporter families among differentially expressed transporter genes in each comparison.

Comparison of transporter DEGs between the two datasets identified 31 commonly downregulated and 20 commonly upregulated genes (Figure 4B). Further classification revealed that MFS transporters represented the largest group of differentially expressed transporter genes (60 genes), followed by ABC transporters (31 genes) (Figure 4C). Both families included shared and comparison-specific DEGs, with MFS transporters accounting for the largest proportion.

Together, these results revealed widespread transcriptional alterations in membrane transporter genes associated with the D-RNA-horboring FbLFV1 infection state, characterized predominantly by reduced expression of MFS and ABC transporters.

### 3.6. Effect of environmental and cellular stress conditions on the FbLFV1 and its D-RNA-associated growth phenotype

Fungal growth was examined under different culture and stress conditions to determine whether the growth phenotype associated with D-RNA was influenced by environmental conditions. *F. graminearum* sensu stricto (reference), *F. boothii* Ep-BL13, and its variants (SV and DV) were cultured on PDA, Vogel’s minimal medium, and PDA supplemented with NaCl, sorbitol, Congo red, or SDS (Figure 5). NaCl and sorbitol were used to impose salinity and hyperosmotic stresses, whereas Congo red and SDS were used to challenge cell-wall and membrane integrity, respectively.

**Fig. 5.**
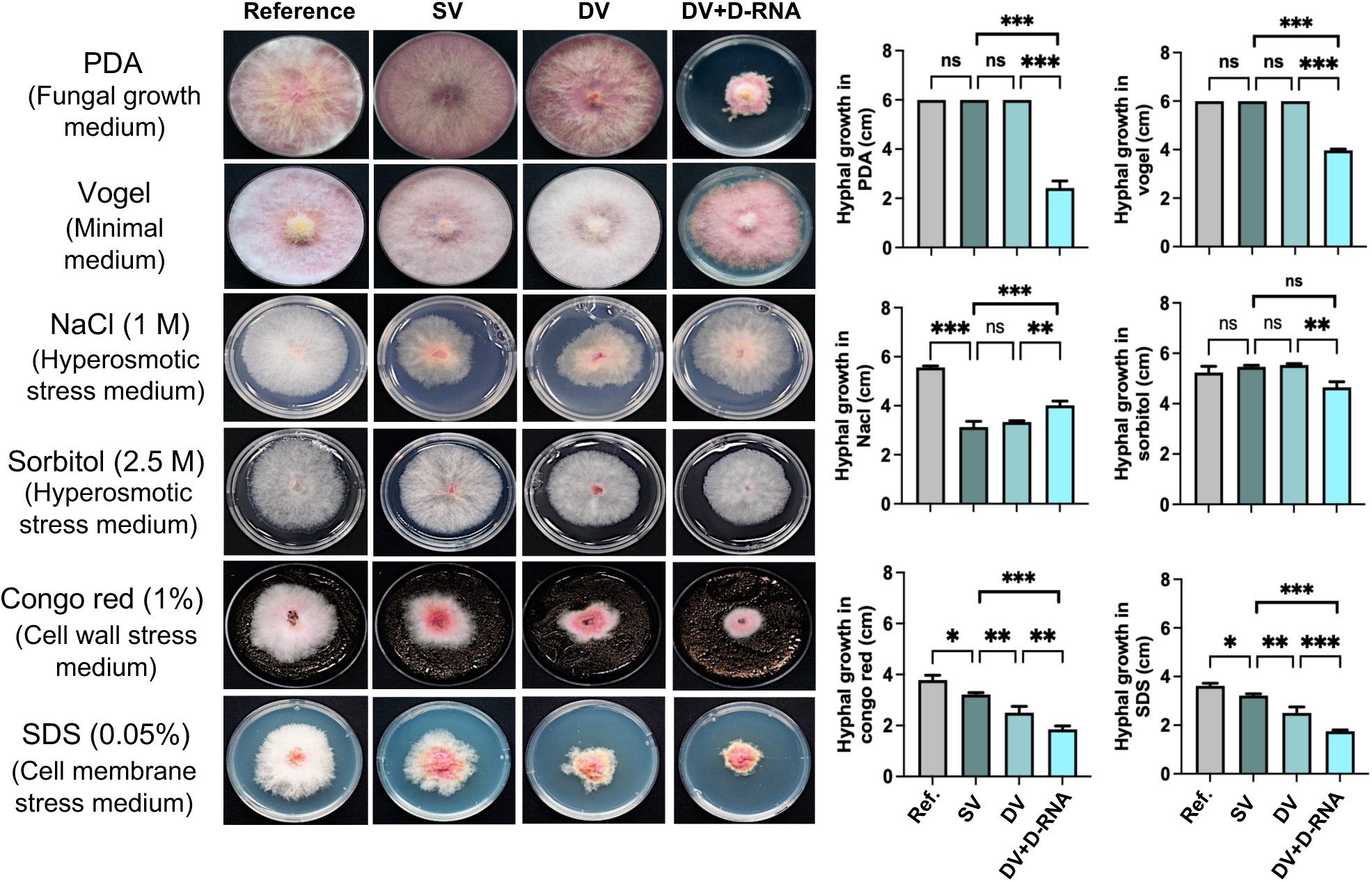
Effect of environmental stress-inducers on *F. boothii* growth under FbLFV1 and D-RNA infection. DV+D-RNA and its D-RNA-free isogenic strains SV and DV, along with the reference strain, were grown on different stress-inducing media with reported chemical concentration sets (indicated on the left) at 25℃. Colony diameters at 5 days after transplanting were recorded and photographed. Data are graphically represented as mean ± SD (*n* = 3) (right panels). On the Congo red and SDS-supplemented medium, mimicking cell wall and membrane stress, respectively, D-RNA-free fungal strains exhibited restricted growth, while DV+D-RNA showed a minimal reduction in hyphal growth. Under other stresses, DV+D-RNA showed unexpected growth recovery relative to the plain PDA plate. Statistical analyses were performed using One-way ANOVA followed by Tukey’s HSD post-hoc test. ns, non-significant; \**p* < 0.05; \*\**p* < 0.01; \*\*\**p* < 0.001.

On PDA, D-RNA-free isolates, SV, DV, and reference, showed comparable radial growth, whereas DV+D-RNA exhibited a marked reduction in colony growth, similar to that shown in Figure 1. Interestingly, the growth restriction of DV+D-RNA was partially alleviated on Vogel’s minimal medium and under NaCl- and sorbitol-supplemented conditions. In contrast, the D-RNA-free isolates exhibited altered growth compared with PDA. These observations indicate that the growth-restricted phenotype of DV+D-RNA is influenced by environmental conditions, with selected conditions partially alleviating its growth defect.

In contrast, Congo red and SDS treatments resulted in pronounced reductions in colony growth in both D-RNA-free and D-RNA-harbouring isolates compared with their respective PDA controls (Figure 5). These observations suggest that the D-RNA-associated growth phenotype may be linked to altered cell wall and/or membrane homeostasis.

### 3.7. Effect of plant-derived essential oils and chemical fungicides on the FbLFV1 and its D-RNA-associated growth phenotype

To further investigate whether the FbLFV1 and D-RNA-associated growth phenotype was influenced by antifungal compounds, three plant-derived essential oils (EOs) and four commercial fungicides were examined. Essential oils and their major constituents can exert antifungal activity through disruption of fungal membrane structure and function (Kou et al., 2023; Liu et al., 2024). The major constituents of each commercial EO were identified by GC–MS (Supplementary Table S6). All fungal strains were cultured on PDA supplemented with EO, with the corresponding ethanol-treated medium used as the solvent control (Figure 6).

**Fig. 6.**
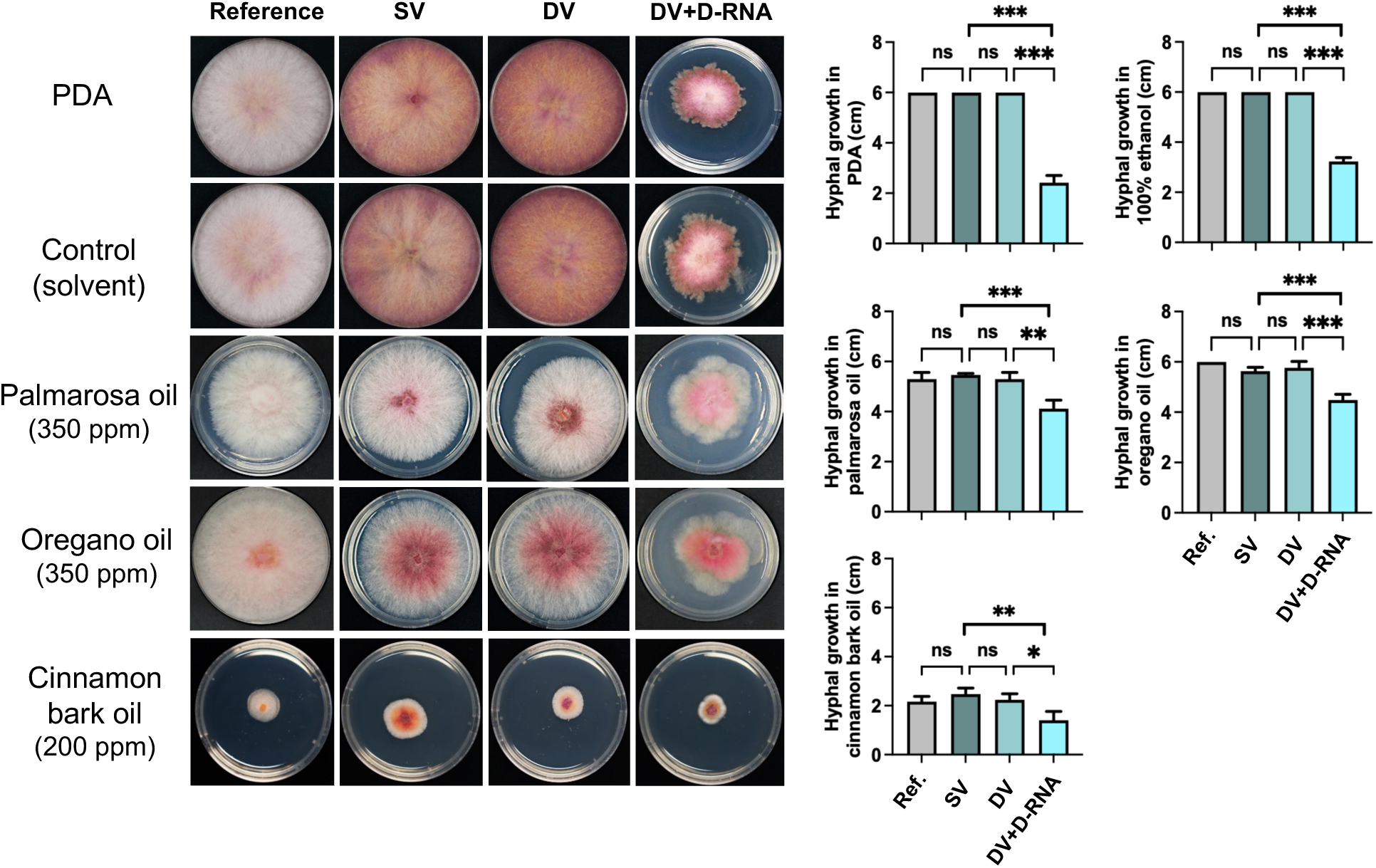
Effect of essential oils (EOs) on *F. boothii* growth under FbLFV1 and D-RNA infection. DV+D-RNA and its D-RNA-free isogenic strains SV and DV, along with the reference strain, were grown on different plant-derived EOs at different concentration sets (indicated on the left), at 25℃. Colony diameters at 5 days after transplanting were recorded and photographed. Data are graphically represented as mean ± SD (*n* = 3) (right panels). On the cinnamon bark EO, D-RNA-free and DV+D-RNA fungal strains exhibited restricted growth. Statistical analyses were performed using One-way ANOVA followed by Tukey’s HSD post-hoc test. ns, non-significant; \**p* < 0.05; \*\**p* < 0.01; \*\*\**p* < 0.001.

Palmarosa and oregano oils produced comparatively limited effects on the radial growth of the D-RNA-free strains under the tested conditions. Ep-BL13 (DV+D-RNA) maintained its characteristic growth-restricted phenotype in the solvent control and under these EO treatments, although its growth response varied depending on the oil. In contrast, cinnamon bark oil strongly restricted radial growth of all four strains, resulting in markedly smaller colonies than those observed with the solvent control and other EO treatments (Figure 6). GC–MS analysis identified cinnamaldehyde as the major constituent of cinnamon bark oil (54%; Supplementary Table S6). Cinnamaldehyde has previously been reported to disrupt fungal membrane integrity and interfere with ergosterol biosynthesis (Doyle and Stephens, 2019; Wei et al., 2020).

In addition to EOs, the growth responses of the fungal isolates were evaluated following exposure to four fungicides representing different FRAC groups (Supplementary Figure S4). This was especially true for the FRAC Group 3 fungicides, which inhibit sterol 14-α-demethylase (*CYP51*), a key enzyme in ergosterol biosynthesis (Fan et al., 2013). Under the tested conditions, Ep-BL13 (DV+D-RNA) did not grow at all as compared with the reference strain. In addition, in other treatments, altered morphologies were observed in Ep-BL13. Thus, although the morphological changes were not restricted to the sterol biosynthesis inhibitor, the response to the Group 3 fungicides provides an additional phenotypic observation relevant to the altered ergosterol-associated processes identified in Ep-BL13.

### 3.8. The loss of hyphal membrane structural integrity by infection by D-RNA-harboring FbLFV1

Ergosterol is a critical sterol component of the fungal plasma membrane, required for maintaining membrane integrity, fluidity, and hyphal elongation (Douglas and Konopka, 2014). Filipin, a polyene antibiotic, is commonly used to visualize ergosterol distribution in fungal cells. To investigate membrane stress induced by infection with FbLFV1 with the D-RNA, freshly germinated hyphae were stained with filipin (1 μg/mL) for 20 min in the dark. Fluorescence microscopy revealed a severe loss of filipin signal both within the hyphal cytoplasm (white asterisk) and along the plasma membrane (red arrows), indicating extensive loss of cellular content or compartmental cell death together with disruption of membrane structural integrity (Figure 7A).

**Fig. 7.**
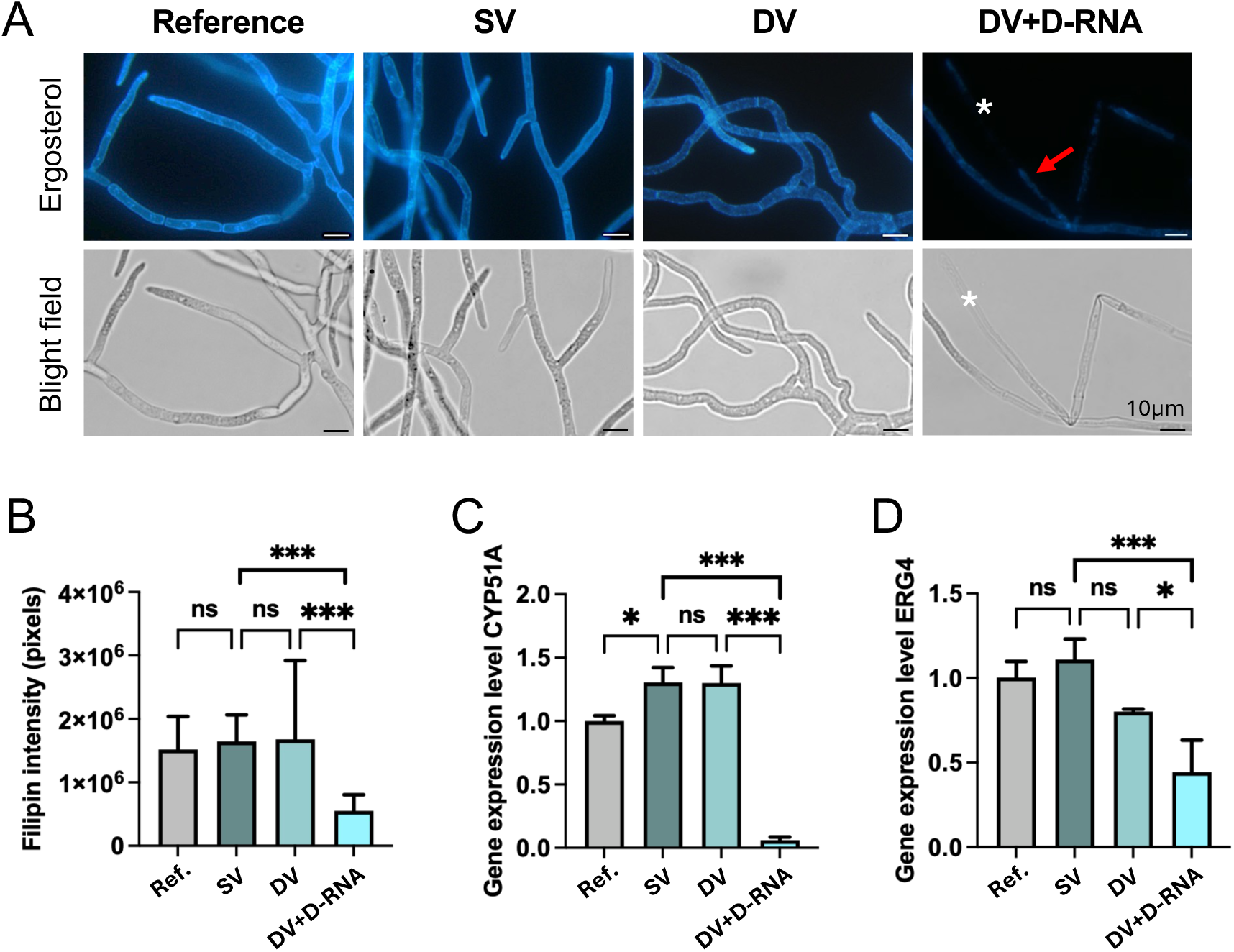
The loss of hyphal membrane integrity correlates with reduced expression levels of ergosterol biosynthesis genes. **(A)** Fresh hyphae collected from all four strains were stained with filipin (1 µg/mL) for 20 min. Fluorescent images were captured using a DAPI filter setting. Lack of membrane integrity is demonstrated by the absence of filipin staining at the hyphal membrane (marked by red arrows). White arrows indicate compartmental cell death in the hyphae. Scale bar = 10 µm. **(B)** Quantification of filipin fluorescence intensity, measured using ImageJ software. Data are represented as mean ± SD (n = 22). **(C)** The transcript expression levels of key genes *ERG11/CYP51A* and **(D)** *ERG4* involved in ergosterol biosynthesis were analyzed using qRT-PCR. Statistical analyses were performed using One-way ANOVA followed by Tukey’s HSD post-hoc test. ns, non-significant; *p < 0.05; **p < 0.01; ***p < 0.001, ****p < 0.0001.

Interestingly, a subset of DV hyphae displayed partial loss of filipin staining, suggesting that FbLFV1 alone moderately affects membrane integrity (Supplementary Figure S5). However, the majority of DV hyphae retained normal ergosterol localization with strong fluorescent intensity (Figure 7A). In contrast, SV exhibited continuous membrane-associated filipin staining comparable to the reference *F.graminearum*, indicating that FbMV1 likely does not impair membrane integrity (Figures 7A and B).

To further validate disruption of the ergosterol biosynthesis pathway, the expression levels of ergosterol biosynthesis genes were examined by RT-qPCR. Two key biosynthesis genes, *CYP51A* and *ERG4* (Figures 7C and D), as well as other genes involved (Supplementary Figure S6), were significantly (∼26-fold for *CYP51A* and 2–3-fold for *ERG4*) down-regulated in Ep-BL13 compared with other D-RNA–free counterparts, supporting the filipin staining observations and indicating that FbLFV1 and D-RNA cooperatively impair ergosterol biosynthesis on PDA. Note that this transcriptional modulation was not observed in transcriptomic analysis using fungal mycelia grown in PDB liquid media (Supplementary Figure S7). These results may explain why the fungal biomass of DV+D-RNA grown in PDB and on PDA differed significantly (Figures 1B and S1). In addition, when fungal hyphae were stained with calcofluor white, all fungal strains, including DV+D-RNA, demonstrated uniform fluorescence, confirming that FbLFV1 and its D-RNA only impose cell membrane stress, not cell wall stress, to a significant degree (Supplementary Figure S8).

## 4. Discussion

### 4.1. An unusual host-debilitating role of the FbLFV1-derived D-RNA

In the present study, the FbLFV1-derived D-RNA characterized was associated with pronounced impairment of fungal development, including reduced vegetative growth, abnormal conidiophore development, smaller conidia, and reduced germ-tube growth, resulting in overall growth defects (Figure 1). Thus, rather than merely representing a truncated derivative of FbLFV1, this D-RNA appears to contribute an additional host-debilitating phenotype. However, whether D-RNA interferes with replication or accumulation of its parental virus, FbLFV1, has not yet been determined.

A comparable, although uncommon, phenomenon has been reported for Trichoderma harzianum hypovirus 1 (ThHV1) and its defective RNA, ThHV1-S (You et al., 2019). Fungal isolates carrying both ThHV1 + ThHV1-S exhibited reduced vegetative growth and mycoparasitic activity, whereas isolates carrying ThHV1 alone showed a substantially milder phenotype. Interestingly, ThHV1-S retains a large ORF encoding conserved replication-associated domains, including RdRp. This genomic organization raises the possibility that ThHV1-S may retain the capacity for autonomous replication. However, its independence from the parental ThHV1 has not been experimentally demonstrated, as isolates carrying ThHV1-S alone could not be obtained (You et al., 2019). A better-studied example is Cryphonectria hypovirus 3 (CHV3) with a (+)RNA genome of 9.8 kb and its defective RNA (RNA2) of 3.6 kb (Hisano et al., J.Virol., under revision). The presence of RNA2 results in reduced *in vitro* growth and hypovirulence of the chestnut blight fungus, thus enhancing the biocontrol potential of CHV3. Reverse genetics of CHV3 RNA2 revealed that RNA2 depends on CHV3 for viability and the RNA2-encoded protein is required for exerting the above-mentioned activities.

The FbLFV1-derived D-RNA contains a large internal deletion of approximately 10.2 kb, retaining only the terminal coding regions of the parental genome. Unlike ThHV1-S, the FbLFV1-derived D-RNA does not retain a complete RdRp coding region, suggesting that its replication is dependent on replication machinery supplied by the parental FbLFV1. Nevertheless, this dependence remains to be experimentally confirmed.

### 4.2. Predicted mechanism of fungal growth defects associated with D-RNA-harboring FbLFV1

Our phenotypic and transcriptomic findings suggest that FbLFV1 and D-RNA-associated growth defects involve alterations in membrane homeostasis and cellular regulatory processes. A hypothetical molecular mechanism of fungal growth defects conferred by FbLFV1 and its D-RNA is proposed as shown in Figure 8. The contrasting enrichment of nuclear regulatory processes among downregulated genes and membrane lipid metabolism, GPI-anchor biosynthesis, and endomembrane-associated functions among upregulated genes suggests extensive transcriptional changes in D-RNA-containing isolates (Figure 3).

**Fig. 8.**
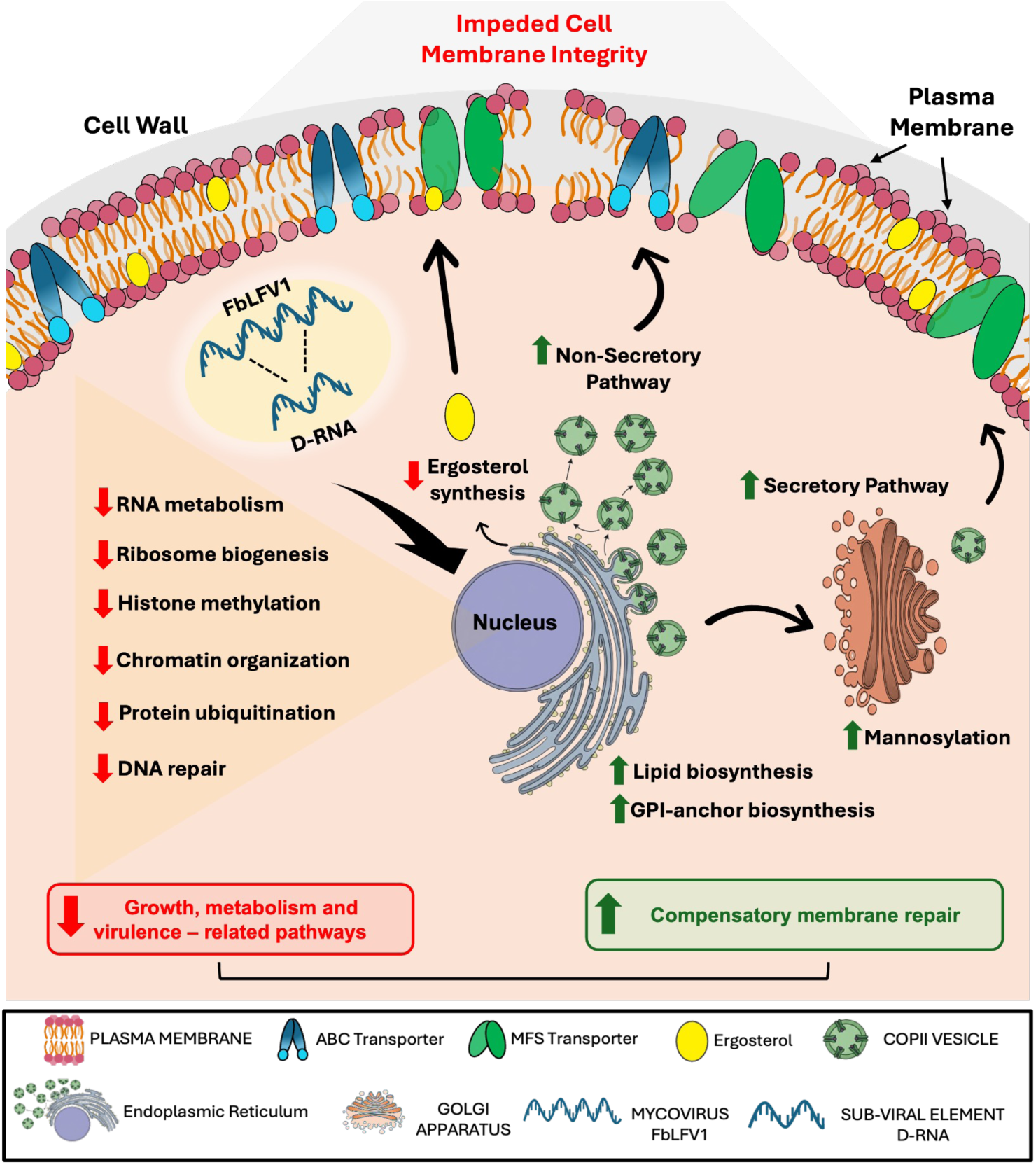
Proposed model of FbLFV1 and D-RNA-mediated hypovirulence in *Fusarium boothii*. FbLFV1/D-RNA infection is associated with coordinated suppression of nuclear and growth-related processes, including chromatin regulation, DNA repair, RNA metabolism, and ribosome biogenesis (shown in red arrows), together with induction of membrane- and endomembrane-associated processes, including lipid and phospholipid metabolism, glycosylation, GPI-anchor biosynthesis, and secretory and non-secretory-mediated transport (shown in green arrows). Concurrent downregulation of membrane transporter genes and disruption of ergosterol homeostasis indicate impaired membrane function. The induction of membrane-remodeling and trafficking pathways is therefore proposed to represent a compensatory response to disturbed membrane homeostasis that is insufficient to restore normal cellular function. The combined suppression of growth-related processes and impaired membrane homeostasis is proposed to contribute to reduced fungal growth, abnormal development, and attenuated pathogenicity of *F. boothii* Ep-BL13.

The predominant downregulation of membrane transporter genes, particularly those belonging to the ABC and MFS families (Figure 4), may affect nutrient acquisition, ion homeostasis, detoxification, and other membrane transport functions important for fungal growth and pathogenicity (Perlin et al., 2014; Stergiopoulos et al., 2002). Similarly, transcriptional alterations in membrane transport-related genes have been reported in *F. boothii* infected with Fusarium graminearum virus 1 (FgV1) DK21 (Paudel et al., 2022). These observations suggest that transcriptional changes in membrane transport systems may represent a recurring feature of mycovirus-associated physiological alterations in *Fusarium*.

In parallel, Ep-BL13, the original hypovirulent *F. boothii* strain, exhibited reduced membrane-associated filipin fluorescence, decreased ergosterol accumulation, and downregulation of selected ergosterol biosynthesis genes, including *ERG4* and *CYP51A,* further suggesting altered sterol homeostasis (Figure 7 and Supplementary Figure S6). The upregulation of membrane-associated processes (Figure 3B) may represent a compensatory response to altered membrane physiology, given the importance of the endomembrane system in membrane maintenance and polarized fungal growth (Dimou et al., 2020; Dimou and Diallinas, 2020). However, because the transcriptomic analysis was performed using PDB-grown mycelia, whereas reduced ergosterol accumulation was observed under PDA culture conditions, the relationship between these findings remains to be established.

Additional transcriptional changes were observed in the [SV vs. DV+D-RNA] comparison (Supplementary Figure S9 and Supplementary Table S4). The 791 DEGs identified in this comparison represent additional changes associated with the broader transition from the non-hypovirulent (SV) state to the hypovirulent (DV+D-RNA) state, and showed enrichment of several membrane-associated processes also identified among the 1,289 shared DEGs, including lipid metabolism and glycosylation, together with terms related to sphingolipid metabolism, protein folding, autophagy, vacuolar organization, and chromatin remodeling, suggesting that the complete hypovirulent state involves additional alternations in cellular homeostasis and stress-associated processes beyond the function of the D-RNA.

### 4.3. Environmental dependence of the FbLFV1 and D-RNA-associated phenotype

The environmental-stress assays unexpectedly showed that the growth phenotype associated with FbLFV1 and D-RNA infection was strongly dependent on the-growth conditions. The severe growth restriction of Ep-BL13 (DV+D-RNA) observed on PDA was partially alleviated on Vogel’s minimal medium and under NaCl- and sorbitol-supplemented conditions (Figure 5). The improved growth of Ep-BL13 under both hyperosmotic stressors (NaCl and sorbitol) suggests that extracellular osmolarity may influence the expression of its growth-restricted phenotype. Similar partial restoration of growth under hyperosmotic conditions has been reported in *Fusarium verticillioides* (Zhang et al., 2015) and *F. oxysporum* mutants (B. Li et al., 2019) with impaired cell wall integrity or intracellular trafficking, supporting a possible relationship between osmotic balance and fungal cell-envelope function.

In contrast, Congo red and SDS treatments restricted colony growth in both D-RNA-free isolates (SV and DV) and Ep-BL13 (DV+D-RNA) relative to their respective PDA controls (Figure 5). As Congo red interferes with cell wall organization and SDS perturbs membrane-associated functions, these observations indicate that both cell wall- and membrane-associated stress conditions adversely affect fungal growth. A comparable stress-based approach was previously used to biologically characterize Alternaria alternata hypovirus 1 in *Alternaria alternata*, demonstrating that the virus affected fungal cell-wall integrity (H. Li et al., 2019).

Essential-oil treatments provided an additional challenge to fungal growth and membrane-associated functions. Among the three essential oils examined, cinnamon bark oil produced the strongest growth inhibition across the tested isolates, including D-RNA harboring Ep-BL13 (Figure 6). GC-MS analysis identified cinnamaldehyde as its predominant component (Supplementary Table S6). Cinnamaldehyde has previously been shown to disrupt membrane integrity and suppress ergosterol biosynthesis in *Fusarium*, including reductions in *ERG11*, *ERG6*, and *ERG4* expression (Wei et al., 2020). The pronounced restriction of Ep-BL13 under different membrane-perturbing conditions, considered together with its reduced ergosterol content (Figures 7C, D) and altered filipin staining (Figures 7A, B), transporter dysregulation (Figure 4), and enrichment of membrane-remodeling pathways (Figure 3B), is consistent with membrane homeostasis being an important component of the FbLFV1 and D-RNA-associated phenotype.

### 4.4. Culture-dependent expression of FbLFV1 and D-RNA-associated growth defects

The phenotypic consequences of infection by FbLFV1 with D-RNA differed substantially according to the fungal growth culture conditions. DV+D-RNA exhibited a severe growth defect on PDA (Figures 1B, C), whereas this phenotype was partially alleviated under PDB culture conditions (Figure S1). Culture-dependent regulation of ergosterol biosynthesis may explain this phenotypic variation. Several ergosterol-biosynthesis genes were suppressed in PDA-grown mycelia (Supplementary Figure S6), whereas comparable transcriptional changes were not evident in PDB-grown cultures (Supplementary Figure S7). Growth of filamentous fungi across a solid surface differs from that in liquid media. On a solid surface, hyphal growth depends on continuous polarized hyphal extension. Rapid tip growth requires extensive plasma-membrane insertion, cell-wall extension, secretory-vesicle delivery, endocytosis, and membrane recycling at the growing apex (Cairns et al., 2019; Riquelme et al., 2018). For this reason, the requirement for sterol biosynthesis and membrane remodeling may differ between PDA and PDB.

### 4.5. Implications for the biological control of Fusarium head blight

The pronounced reduction in fungal growth and pathogenicity associated with the infection by D-RNA-harboring FbLFV1 highlights the potential value of virus-derived hypovirulence factors for sustainable management of *Fusarium* diseases. Previous work with FgV1-DK21 demonstrated that a hypovirulence-associated mycovirus from *F. boothii* could reduce growth and virulence after experimental transmission to several phytopathogenic fungi by protoplast fusion, supporting the broader concept of mycoviruses as biological-control agents (Lee et al., 2011). As transfection methods for FbLFV1 and D-RNA have not been established yet, this scope is one of future challenges. Similarly, the growth responses of the D-RNA-harboring isolate Ep-BL13 to fungicides representing different FRAC groups (Fungicide Resistance Action Committee, 2026) raise the question of whether D-RNA-associated physiological alterations influence fungal susceptibility to fungicides (Supplementary Figure S4). Further investigation of this possibility may help evaluate the compatibility of mycovirus-based biological control with conventional fungicide treatments. Such combined approaches could be particularly relevant in the context of increasing fungicide resistance in *Fusarium* populations associated with repeated use of single-site fungicides (Jayawardana and Fernando, 2024). More broadly, our findings highlight not only mycoviruses themselves but also naturally occurring defective RNAs as potential sources of novel hypovirulence determinants. Further characterization of their mechanisms, transmission, stability, host range, and efficacy under plant and field conditions may provide a foundation for developing virus- or subviral RNA-based approaches as sustainable components of future *Fusarium* disease-management strategies.

## Data availability

All associated data obtained in this study are kept at the Nagoya University Research Data Storage System, which prohibits modification of the data after uploading. The raw sequencing data have been deposited in the NCBI Sequence Read Archive (SRA) under Bioproject accession number PRJNA1483803.

## Acknowledgments

V.A. gratefully acknowledges the financial support provided by the Japanese Government (MEXT) Scholarship, awarded through the Embassy of Japan in India. A.A. is awarded the JSPS fellowship (L13555) and is grateful. We also thank Haowei Hu for his technical assistance. This manuscript was edited by AI for English editing before submission.

## Author contributions

Vanshika Abbhi: data curation, formal analysis, Investigation, methodology, visualization, Writing – original draft, Writing – review and editing; Yurisa Sato: investigation, Maurizio Camagna: methodology, software; Kazuma Uesaka: methodology, software; Adane Abraham: conceptualization, resource, Writing – review & editing; Takamasa Suzuki: investigation; Haruhisa Suga: conceptualization, Supervision, Writing – review & editing; Nobuhiro Suzuki: conceptualization, Writing – review & editing, Funding acquisition; Sotaro Chiba: conceptualization, data curation, supervision, validation, Writing – review & editing, Funding acquisition.

