## Supplemental Figures for "Orchestration of Fusarium boothii large flexivirus 1 and its defective RNA in the disruption of cellular membrane homeostasis and growth defects in *Fusarium boothii*"

**Supplementary Table S1. List of primers used in this study.**

**Supplementary Table S2. RNA-seq read counts and alignment statistics for *Fusarium boothii* isolates with different viral infection statuses.**

**Supplementary Table S3. Significantly differentially expressed genes identified between SV and DV isolates.**

**Supplementary Table S4. Significantly differentially expressed genes identified between SV and DV+D-RNA isolates.**

**Supplementary Table S5. List of significantly differentially expressed genes identified between DV and DV+D-RNA.**

**Supplementary Table S6. Chemical composition of essential oil assayed using GC-MS.**

**Supplementary Fig. S1. Assessment of fungal biomass production in liquid PDB culture.**
**(A)** Schematic illustration of the inoculation procedure created using https://BioRender.com. Mycelial plugs were obtained from actively growing fungal colonies using a sterile cork borer. The agar medium attached to the hyphal plug was carefully removed with a sterile scalpel, and the resulting mycelial plug was transferred into 40 mL of potato dextrose broth (PDB). Cultures were incubated at 25°C for 7 days under stationary conditions. **(B)** Representative images of the four fungal cultures after 7 days of growth in PDB. **(C)** Quantitative analysis of fungal biomass based on fresh weight measurements. Mycelia were harvested after 7 days of incubation, excess liquid medium was removed, and fresh biomass was determined. Data are represented as mean ± SD (n = 3). Statistical analyses were performed using One-way ANOVA followed by Tukey’s HSD post-hoc test. ns, non-significant.

**Supplementary Fig. S2. Conidia production rates of *F. boothii* Ep-BL13 and variant strains in mung bean medium at 5 days (mean ± SD, n = 3).** Conidia numbers in 40 mL were compared. Statistical analyses were performed using One-way ANOVA followed by Tukey’s HSD post-hoc test. ns, non-significant; $*p < 0.05$; $**p < 0.01$; $***p < 0.001$.

**Supplementary Fig. S3. Quality assessment of RNA-seq samples. (A)** Principal component analysis (PCA) of the nine RNA-seq libraries showing clustering of biological replicates according to viral infection status. **(B)** Pearson correlation heatmap of normalized gene expression values among all samples, demonstrating high reproducibility within biological replicates.

**Supplementary Fig. S4: Biological stress analysis of D-RNA using different FRAC-classified fungicides.** Comparison of the phenotypic growth of fungal strains: reference strain *F. graminearum* (*F.g*-s.str with Ep-BL13 (DV+D-RNA) on different concentrations of fungicides supplemented PDA plates. Fungal growth on PDA medium is shown in Figure 1. Colonies were grown for 5 days at 25ºC. Data are represented as mean ± SD ($n = 3$). Statistical analyses were performed using Two-way ANOVA followed by Sidak’s multiple comparison test. ns, non-significant; *$p < 0.05$; **$p < 0.01$; ***$p < 0.001$, ****$p < 0.0001$.

**Supplementary Fig. S5. Filipin staining reveals predominantly intact plasma membrane integrity in DV, with occasional membrane-defective hyphae.** The majority of DV hyphae exhibited strong membrane-associated filipin fluorescence, indicating normal ergosterol localization and intact plasma membrane integrity. However, occasional hyphae displayed phenotypes similar to those observed in the D-RNA-infected strain Ep-BL13 (DV+D-RNA), including loss of cytoplasmic filipin staining (white asterisks). In addition, localized loss of membrane-associated filipin fluorescence (red arrows) was observed in some hyphal regions, indicating partial disruption of plasma membrane structural integrity.

**Supplementary Fig. S6. RT-qPCR analysis of ergosterol biosynthesis-related gene expression in virus-infected *F. boothii* strains cultured on PDA.** Relative expression levels of 9 ergosterol biosynthesis pathway genes were quantified in DV + D-RNA, DV, SV, and the reference strain. Gene expression levels were normalized against the *ef1α* reference gene and calculated using the 2^−ΔΔCt method. Data are represented as mean ± SD ($n = 3$). Statistical analyses were performed using One-way ANOVA followed by Tukey’s HSD post-hoc test. ns, non-significant; *$p < 0.05$; **$p < 0.01$; ***$p < 0.001$. The ergosterol biosynthesis pathway is constructed using a reference from Alcazar-Fuoli & Mellado (2013). https://www.frontiersin.org/journals/microbiology/articles/10.3389/fmicb.2012.00439/full.

**Supplementary Fig. S7. RT-qPCR analysis of ergosterol biosynthesis-related gene expression in virus-infected *F. boothii* strains cultured on PDB.** Relative expression levels of 9 ergosterol biosynthesis pathway genes were quantified in DV + D-RNA, DV, SV, and the reference strain. Gene expression levels were normalized against the *ef1α* reference gene and calculated using the 2^−ΔΔCt method. Data are represented as mean ± SD ($n = 3$). Statistical analyses were performed using One-way ANOVA followed by Tukey’s HSD post-hoc test. ns, non-significant; $*p < 0.05$; $**p < 0.01$; $***p < 0.001$.

**Supplementary Fig. S8. Calcofluor White staining of fungal cell walls in *Fusarium* isolates.** Representative fluorescence microscopy images of reference, SV, DV, and DV+D-RNA stained with Calcofluor White (Sigma-Aldrich). All four isolates exhibited continuous fluorescence along the hyphal cell walls, with no obvious differences in staining patterns or apparent disruptions in cell wall organization.

**Supplementary Fig. S9. Gene Ontology (GO) enrichment analysis of down-regulated (A) and upregulated (B) 791 DEGs unique to the SV vs. DV+D-RNA comparison group.** Differential expression thresholds were set at $\log_2$ fold change $> 1$ or $< -1$ with an adjusted p-value $\leq 0.05$. BP: Biological process, CC: Cellular component, MF: Molecular function. The GO count is represented by the circle size, and statistical significance is indicated by $p$-values highlighted by color coding, as shown. The x-axis indicates fold enrichment of down- or upregulated genes.

Fig. S1

A

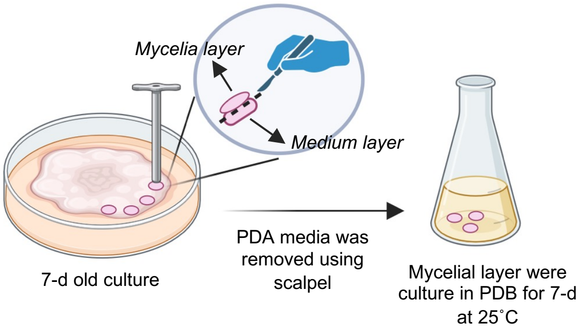

Mycelia layer
Medium layer
7-d old culture
PDA media was removed using scalpel
Mycelial layer were culture in PDB for 7-d at 25˚C


B

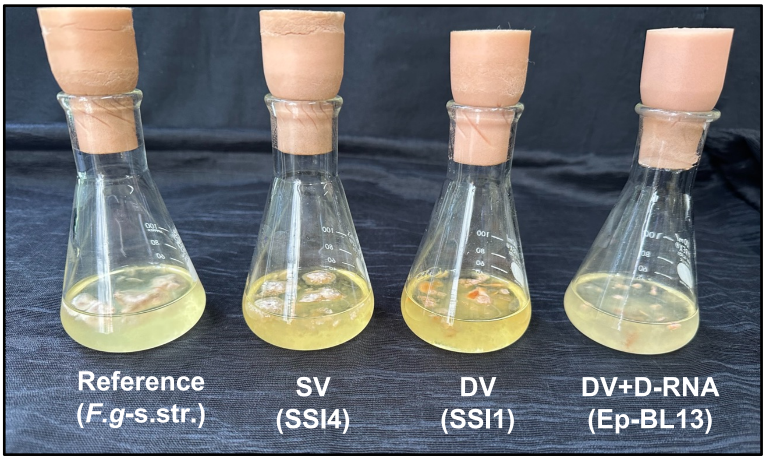

Reference (F.g-s.str.)
SV (SSI4)
DV (SSI1)
DV+D-RNA (Ep-BL13)


C

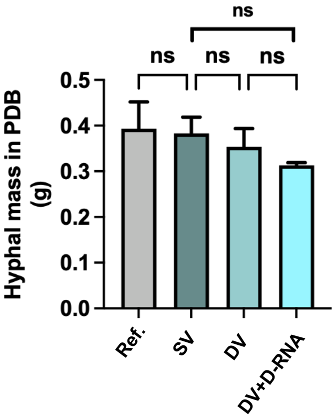

ns
ns
ns
ns
Hyphal mass in PDB (g)
0.5
0.4
0.3
0.2
0.1
0.0
Ref.
SV
DV
DV+D-RNA

Fig. S2

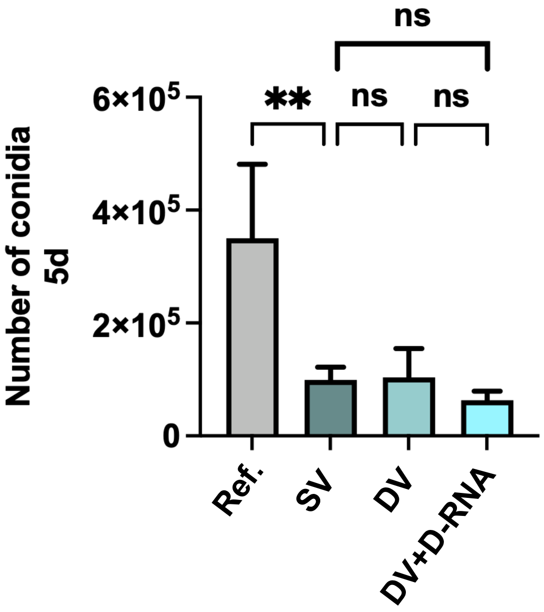

Fig. S3

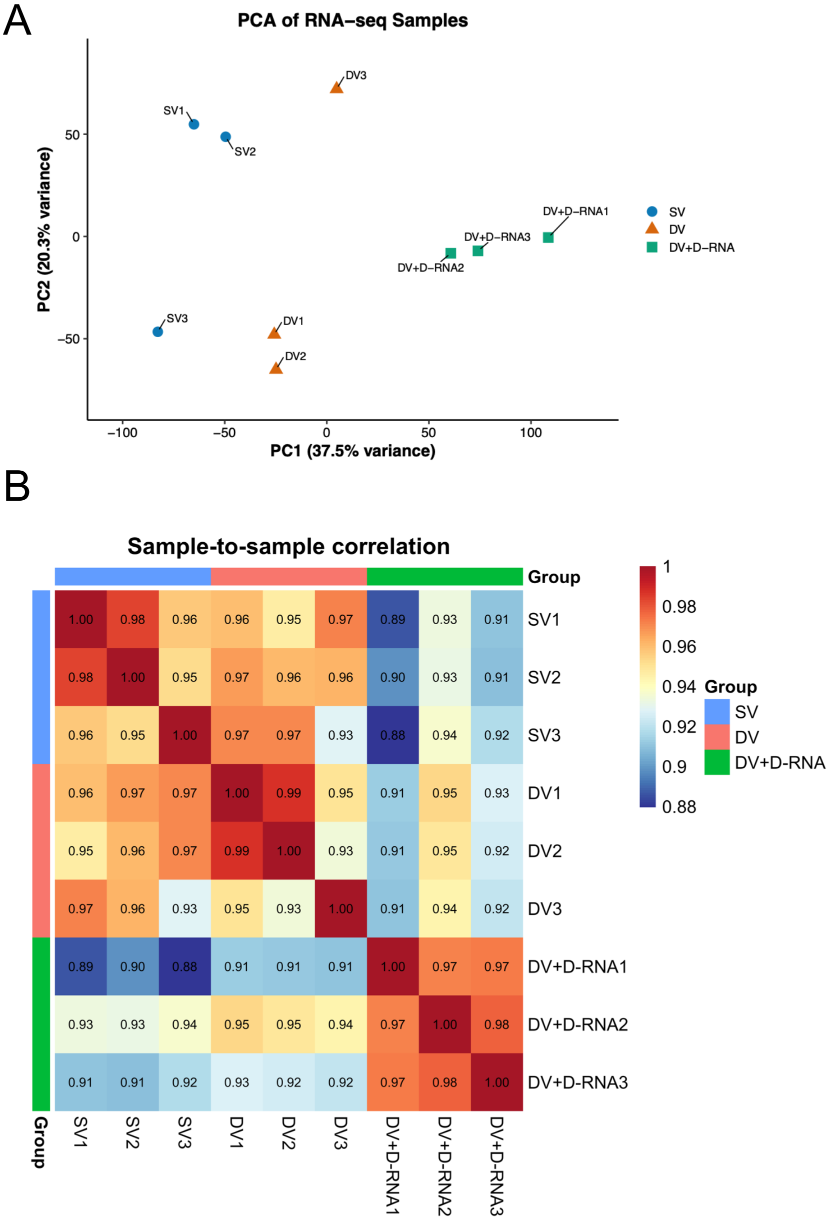

A
PCA of RNA−seq Samples
PC2 (20.3% variance)
50
0
−50
−100
−50
0
50
100
PC1 (37.5% variance)
SV1
SV2
SV3
DV1
DV2
DV3
DV+D−RNA1
DV+D−RNA2
DV+D−RNA3
SV
DV
DV+D−RNA
B
Sample-to-sample correlation
Group
1.00 0.98 0.96 0.96 0.95 0.97 0.89 0.93 0.91 SV1
0.98 1.00 0.95 0.97 0.96 0.96 0.90 0.93 0.91 SV2
0.96 0.95 1.00 0.97 0.97 0.93 0.88 0.94 0.92 SV3
0.96 0.97 0.97 1.00 0.99 0.95 0.91 0.95 0.93 DV1
0.95 0.96 0.97 0.99 1.00 0.93 0.91 0.95 0.92 DV2
0.97 0.96 0.93 0.95 0.93 1.00 0.91 0.94 0.92 DV3
0.89 0.90 0.88 0.91 0.91 0.91 1.00 0.97 0.97 DV+D-RNA1
0.93 0.93 0.94 0.95 0.95 0.94 0.97 1.00 0.98 DV+D-RNA2
0.91 0.91 0.92 0.93 0.92 0.92 0.97 0.98 1.00 DV+D-RNA3
Group SV1 SV2 SV3 DV1 DV2 DV3 DV+D-RNA1 DV+D-RNA2 DV+D-RNA3
1
0.98
0.96
0.94
0.92
0.9
0.88
Group
SV
DV
DV+D-RNA

Fig. S4

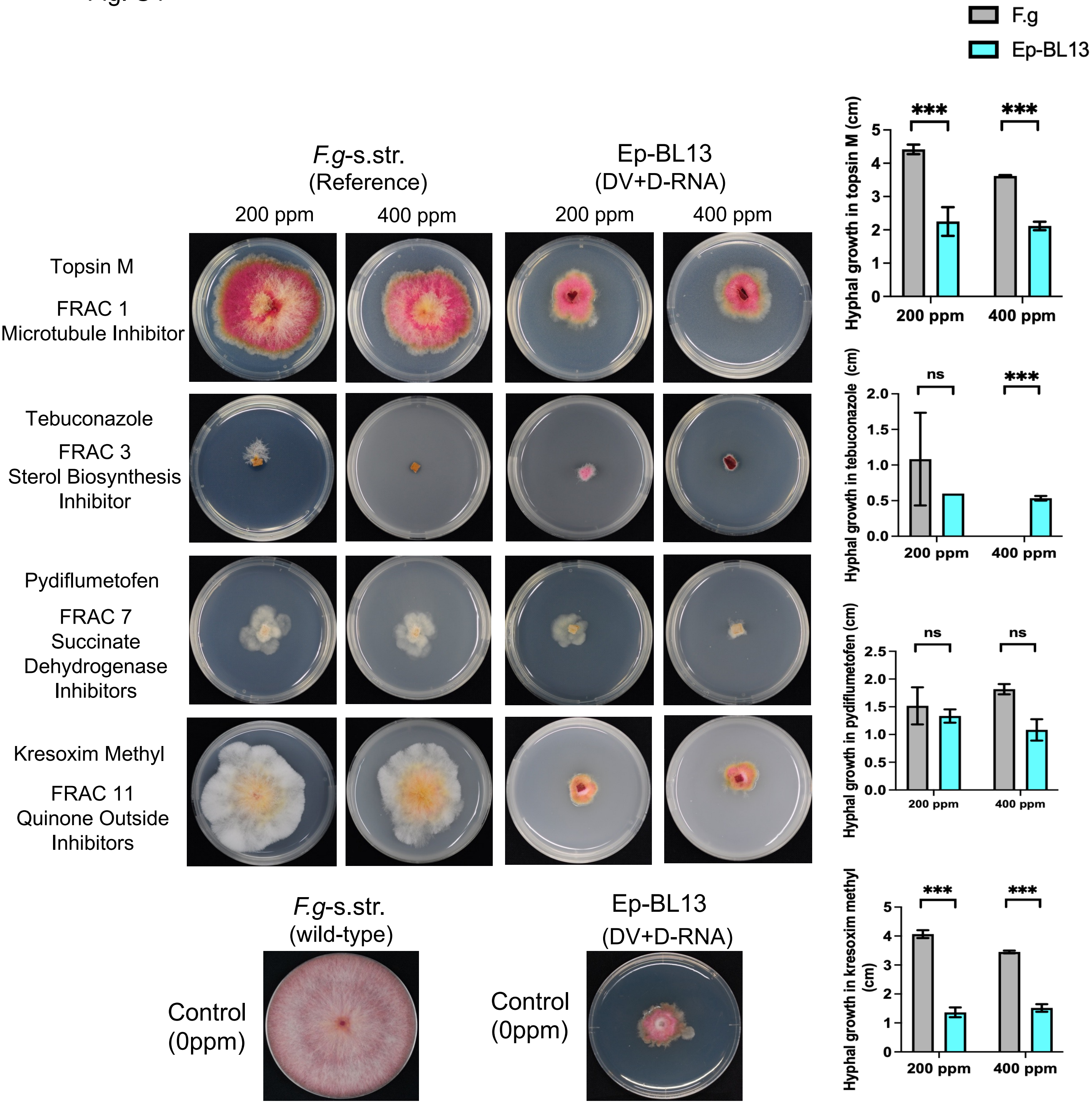

F.g
Ep-BL13
*F.g*-s.str. (Reference)
Ep-BL13 (DV+D-RNA)
200 ppm
400 ppm
200 ppm
400 ppm
Topsin M
FRAC 1 Microtubule Inhibitor
Tebuconazole
FRAC 3 Sterol Biosynthesis Inhibitor
Pydiflumetofen
FRAC 7 Succinate Dehydrogenase Inhibitors
Kresoxim Methyl
FRAC 11 Quinone Outside Inhibitors
*F.g*-s.str. (wild-type)
Control (0ppm)
Ep-BL13 (DV+D-RNA)
Control (0ppm)
Hyphal growth in topsin M (cm)
5
4
3
2
1
0
***
***
200 ppm
400 ppm
Hyphal growth in tebuconazole (cm)
2.0
1.5
1.0
0.5
0.0
ns
***
200 ppm
400 ppm
Hyphal growth in pydiflumetofen (cm)
2.5
2.0
1.5
1.0
0.5
0.0
ns
ns
200 ppm
400 ppm
Hyphal growth in kresoxim methyl (cm)
5
4
3
2
1
0
***
***
200 ppm
400 ppm

Fig. S5

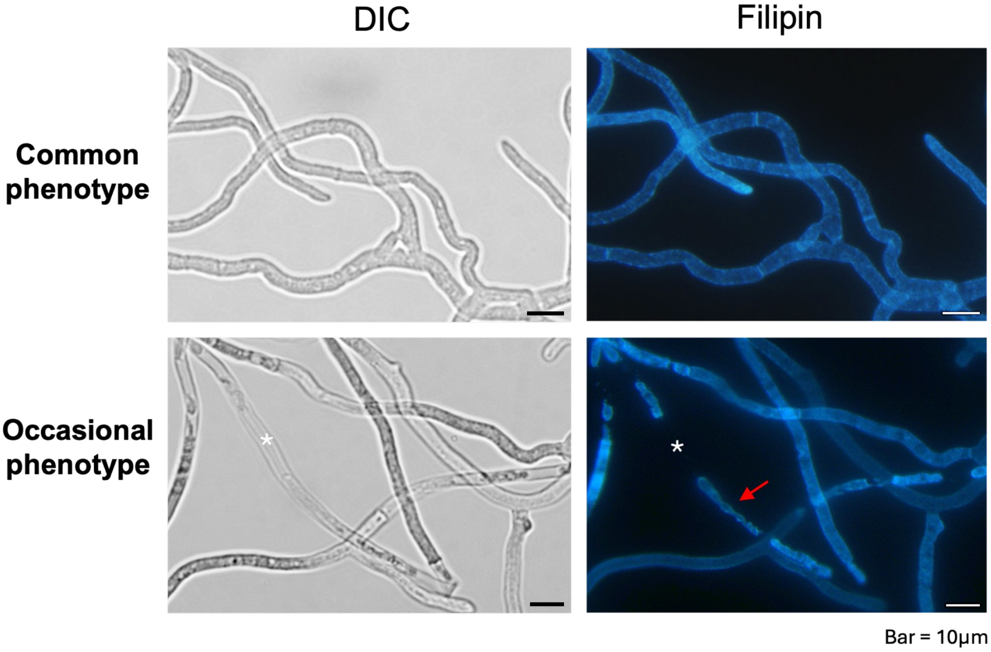

DIC
Filipin
**Common phenotype**
**Occasional phenotype**
*
*
Bar = 10μm

Fig. S6

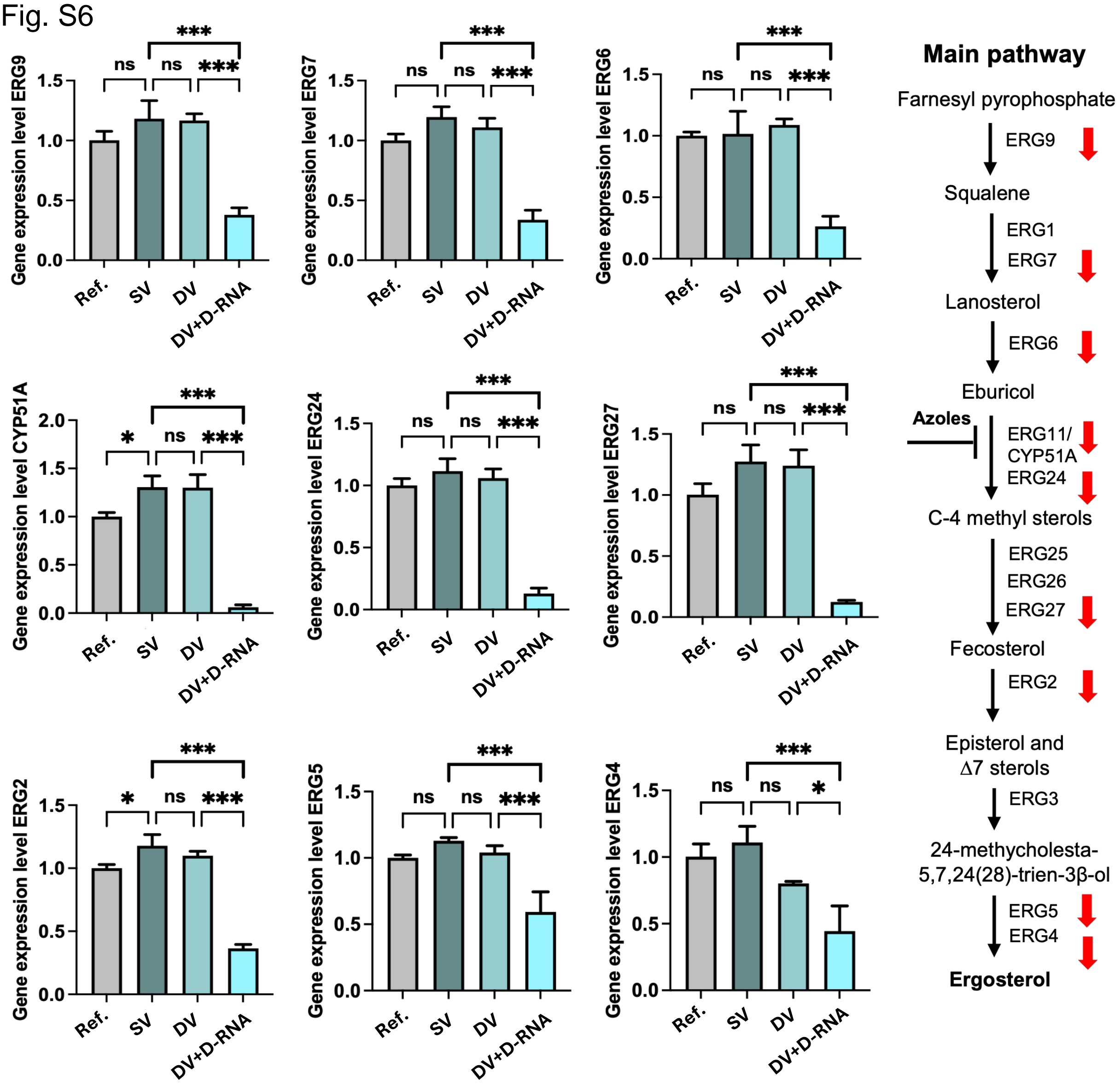


Gene expression level ERG9
0.0 0.5 1.0 1.5
ns ns *** ***
Ref. SV DV DV+D-RNA
Gene expression level ERG7
0.0 0.5 1.0 1.5
ns ns *** ***
Ref. SV DV DV+D-RNA
Gene expression level ERG6
0.0 0.5 1.0 1.5
ns ns *** ***
Ref. SV DV DV+D-RNA
Gene expression level CYP51A
0.0 0.5 1.0 1.5 2.0
* ns *** ***
Ref. SV DV DV+D-RNA
Gene expression level ERG24
0.0 0.5 1.0 1.5
ns ns *** ***
Ref. SV DV DV+D-RNA
Gene expression level ERG27
0.0 0.5 1.0 1.5
ns ns *** ***
Ref. SV DV DV+D-RNA
Gene expression level ERG2
0.0 0.5 1.0 1.5
* ns *** ***
Ref. SV DV DV+D-RNA
Gene expression level ERG5
0.0 0.5 1.0 1.5
ns ns *** ***
Ref. SV DV DV+D-RNA
Gene expression level ERG4
0.0 0.5 1.0 1.5
ns ns * ***
Ref. SV DV DV+D-RNA
Main pathway
Farnesyl pyrophosphate
ERG9
Squalene
ERG1
ERG7
Lanosterol
ERG6
Eburicol
Azoles
ERG11/
CYP51A
ERG24
C-4 methyl sterols
ERG25
ERG26
ERG27
Fecosterol
ERG2
Episterol and
Δ7 sterols
ERG3
24-methycholesta-
5,7,24(28)-trien-3β-ol
ERG5
ERG4
Ergosterol

Fig. S7

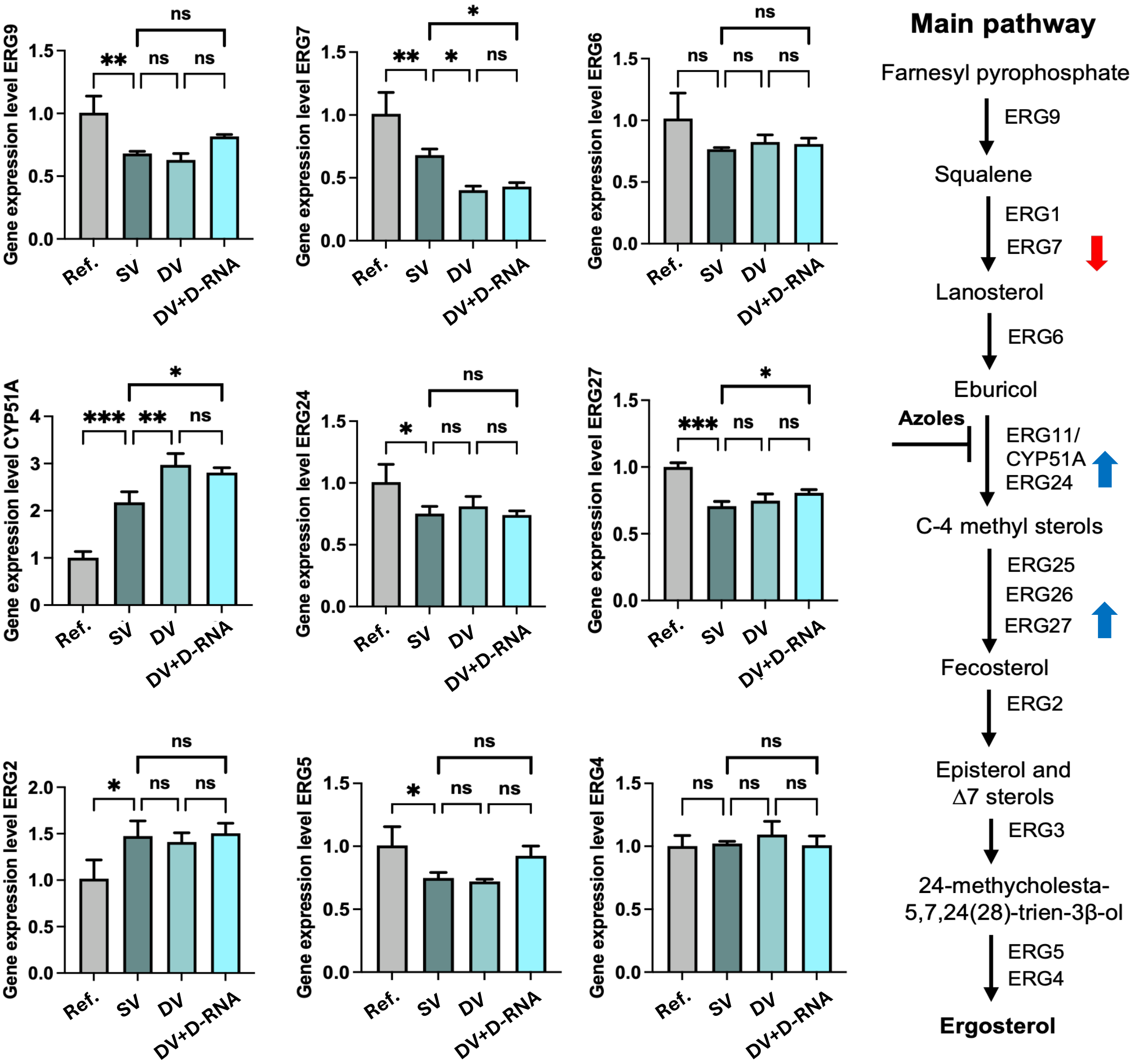

Gene expression level ERG9
1.5
1.0
0.5
0.0
ns
**
ns
ns
Ref.
SV
DV
DV+D-RNA
Gene expression level ERG7
1.5
1.0
0.5
0.0
*
**
*
ns
Ref.
SV
DV
DV+D-RNA
Gene expression level ERG6
1.5
1.0
0.5
0.0
ns
ns
ns
ns
Ref.
SV
DV
DV+D-RNA
Gene expression level CYP51A
4
3
2
1
0
*
***
**
ns
Ref.
SV
DV
DV+D-RNA
Gene expression level ERG24
1.5
1.0
0.5
0.0
ns
*
ns
ns
Ref.
SV
DV
DV+D-RNA
Gene expression level ERG27
1.5
1.0
0.5
0.0
*
***
ns
ns
Ref.
SV
DV
DV+D-RNA
Gene expression level ERG2
2.0
1.5
1.0
0.5
0.0
ns
*
ns
ns
Ref.
SV
DV
DV+D-RNA
Gene expression level ERG5
1.5
1.0
0.5
0.0
ns
*
ns
ns
Ref.
SV
DV
DV+D-RNA
Gene expression level ERG4
1.5
1.0
0.5
0.0
ns
ns
ns
ns
Ref.
SV
DV
DV+D-RNA
Main pathway
Farnesyl pyrophosphate
ERG9
Squalene
ERG1
ERG7
Lanosterol
ERG6
Eburicol
Azoles
ERG11/
CYP51A
ERG24
C-4 methyl sterols
ERG25
ERG26
ERG27
Fecosterol
ERG2
Episterol and
Δ7 sterols
ERG3
24-methycholesta-
5,7,24(28)-trien-3β-ol
ERG5
ERG4
Ergosterol

Fig. S8

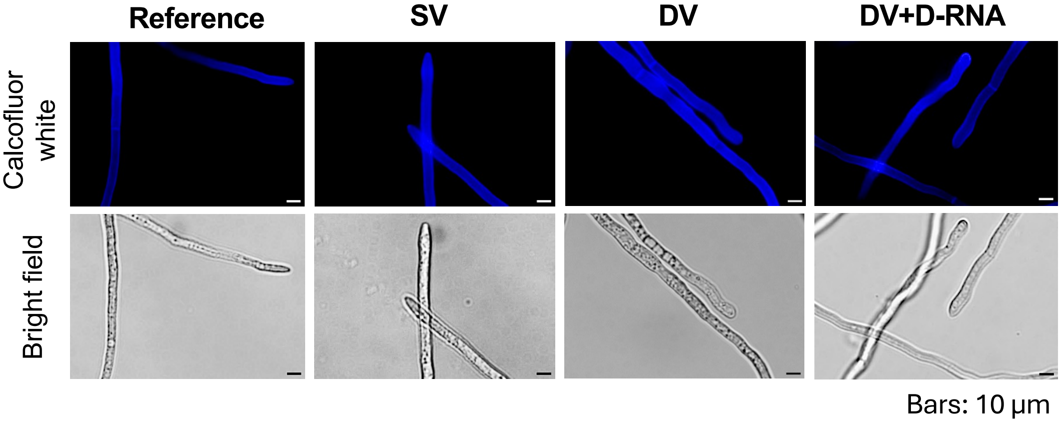

Reference
SV
DV
DV+D-RNA
Calcofluor white
Bright field
Bars: 10 µm

### Fig. S9

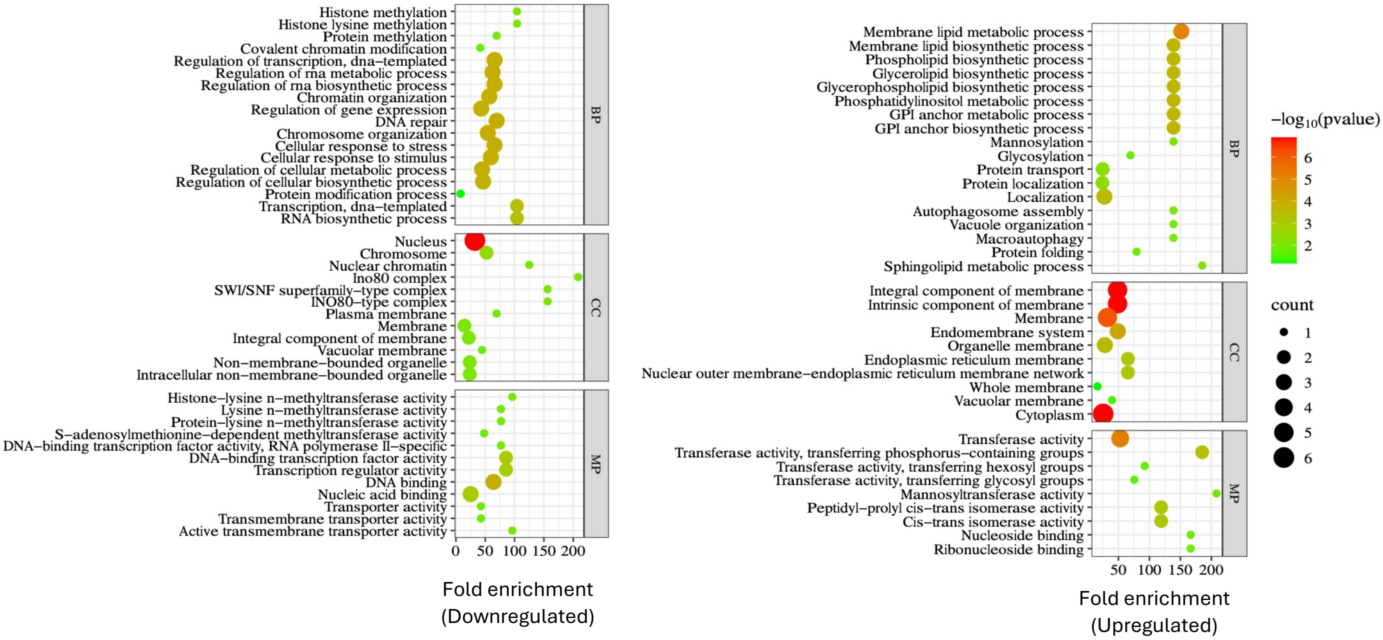

Histone methylation
Histone lysine methylation
Protein methylation
Covalent chromatin modification
Regulation of transcription, dna−templated
Regulation of rna metabolic process
Regulation of rna biosynthetic process
Chromatin organization
Regulation of gene expression
DNA repair
Chromosome organization
Cellular response to stress
Cellular response to stimulus
Regulation of cellular metabolic process
Regulation of cellular biosynthetic process
Protein modification process
Transcription, dna−templated
RNA biosynthetic process
BP
Nucleus
Chromosome
Nuclear chromatin
Ino80 complex
SWI/SNF superfamily−type complex
INO80−type complex
Plasma membrane
Membrane
Integral component of membrane
Vacuolar membrane
Non−membrane−bounded organelle
Intracellular non−membrane−bounded organelle
CC
Histone−lysine n−methyltransferase activity
Lysine n−methyltransferase activity
Protein−lysine n−methyltransferase activity
S−adenosylmethionine−dependent methyltransferase activity
DNA−binding transcription factor activity, RNA polymerase II−specific
DNA−binding transcription factor activity
Transcription regulator activity
DNA binding
Nucleic acid binding
Transporter activity
Transmembrane transporter activity
Active transmembrane transporter activity
MP
0 50 100 150 200
Fold enrichment
(Downregulated)
Membrane lipid metabolic process
Membrane lipid biosynthetic process
Phospholipid biosynthetic process
Glycerolipid biosynthetic process
Glycerophospholipid biosynthetic process
Phosphatidylinositol metabolic process
GPI anchor metabolic process
GPI anchor biosynthetic process
Mannosylation
Glycosylation
Protein transport
Protein localization
Localization
Autophagosome assembly
Vacuole organization
Macroautophagy
Protein folding
Sphingolipid metabolic process
BP
Integral component of membrane
Intrinsic component of membrane
Membrane
Endomembrane system
Organelle membrane
Endoplasmic reticulum membrane
Nuclear outer membrane−endoplasmic reticulum membrane network
Whole membrane
Vacuolar membrane
Cytoplasm
CC
Transferase activity
Transferase activity, transferring phosphorus−containing groups
Transferase activity, transferring hexosyl groups
Transferase activity, transferring glycosyl groups
Mannosyltransferase activity
Peptidyl−prolyl cis−trans isomerase activity
Cis−trans isomerase activity
Nucleoside binding
Ribonucleoside binding
MP
50 100 150 200
Fold enrichment
(Upregulated)
$-\log_{10}$(pvalue)
6
5
4
3
2
count
1
2
3
4
5
6
